# Sampling-Calibrated Adjustment of Perturbation Effects harmonizes Perturb-Seq datasets and improves Virtual Cell models

**DOI:** 10.64898/2026.11.30.769898

**Authors:** Gerold Csendes, Bence Czakó, Zsolt Gyüre, László Mérő, Gema Sanz, Milán Sztilkovics, Kristóf Z. Szalay, Bence Szalai

## Abstract

Large-scale Perturb-seq experiments provide increasingly comprehensive measurements of cellular responses to genetic perturbations, forming a key resource for understanding gene function and developing Virtual Cell models. However, the consistency of perturbation-response representations across studies and the influence of technical factors on their biological interpretation and predictive utility remain poorly understood.

Here, we systematically analyzed seven large-scale CRISPRi Perturb-seq datasets and found that, although the direction of transcriptional responses was moderately reproducible across studies, perturbation effect magnitudes showed strong laboratory-specific similarities. We identified the number of measured cells per perturbation as a major determinant of these differences, with perturbations represented by fewer cells exhibiting systematically inflated pseudo-bulk differential expression magnitudes. Downsampling experiments using unperturbed control cells reproduced this relationship, demonstrating that sampling variability alone can generate substantial apparent perturbation effects.

To address this bias, we developed Sampling-Calibrated Adjustment of Perturbation Effects (SCAPE), a normalization method that calibrates perturbation-response magnitudes against the effect expected from sampling alone. SCAPE reduced laboratory-specific similarities in perturbation effect magnitudes and strengthened their association with independent gene essentiality measurements from DepMap. Furthermore, SCAPE improved perturbation prediction performance across multiple Virtual Cell modelling settings, including cross-context prediction and joint modelling of transcriptomic and viability information.

Together, our findings reveal sampling-dependent distortion as an important and previously underappreciated limitation of large-scale Perturb-seq data and demonstrate that accounting for this effect improves biological interpretability, cross-study comparability, and Virtual Cell modelling.

## Introduction

Predicting cellular responses to genetic or chemical perturbations is a central goal of systems biology and precision medicine. Accurate prediction of perturbation effects in new biological contexts could accelerate target identification, guide experiment prioritization, and ultimately enable personalized therapeutic strategies. While perturbation modelling has a long history in mechanistic and ordinary differential equation–based frameworks (Eduati et al. 2017; Yuan et al. 2021; Montagud et al. 2022), recent advances in large-scale molecular profiling and machine learning have led to the re-emergence of these approaches under the increasingly popular concept of “Virtual Cells” (VCs) (Y. Roohani et al. 2023; Adduri et al. 2026; Wenkel et al. 2026). Artificial intelligence–based virtual cell (AIVC (Bunne et al. 2024)) models aim to predict post-perturbation cellular states, including cell viability, transcriptional responses, and other molecular phenotypes following genetic or chemical perturbations.

Historically, perturbation modelling often relied on (phospho)proteomics measurements, as they directly capture components of signalling cascades activated by perturbations (Eduati et al. 2017; Yuan et al. 2021). More recently, however, the field has shifted toward post-perturbation RNA sequencing (RNA-seq), driven by the scalability, standardization, and comparatively low cost of transcriptomic profiling (Szalai and Veres 2023; Y. Roohani et al. 2023; Adduri et al. 2026; Wenkel et al. 2026; Nilsson et al. 2022). In particular, recent single-cell RNA-seq technologies have enabled perturbation studies at previously unprecedented scale. Perturb-seq approaches coupling CRISPR or CRISPRi perturbations with single-cell transcriptomics enabled genome-wide genetic perturbation studies across multiple cellular contexts (Replogle et al. 2022; Nadig et al. 2024; Huang et al. 2025). Large chemical screens, such as the Parse PBMC cytokine stimulation dataset (Oesinghaus et al. 2025) and the Tahoe drug perturbation screen (Zhang et al. 2026), contain tens to hundreds of millions of single-cell profiles.

Despite the massive scale of these datasets at the single-cell level, perturbation responses are commonly represented and analyzed using pseudo-bulk profiles generated by averaging normalized single-cell expression vectors within each perturbation condition (Verma et al. 2026; Littman et al. 2025), as most current perturbation experiments are coming from in vitro cell lines systems, where cellular heterogeneity is negligible. Consequently, datasets containing hundreds of millions of single cells are effectively reduced to a comparatively small number of perturbation-response centroids (Csendes et al. 2025; Viñas Torné et al. 2026). This representation is widely used both for biological interpretation and for training and evaluating perturbation prediction models. Importantly, most current virtual cell benchmarks also evaluate model performance at the pseudo-bulk level, even when underlying models operate on single-cell data (Schäfer et al. 2026).

One of the most important applications of current perturbation and VC models is predicting perturbation responses in new cellular contexts, such as unseen cell lines or patient-derived biosamples (Arc Virtual Cell Initiative Team and Goodarzi 2026). In principle, such models aim to achieve zero-shot generalization across biological contexts. In practice, however, the limited diversity of currently available Perturb-seq datasets makes true zero-shot generalization difficult. Existing large-scale CRISPR perturbation datasets cover only a small number of cell lines, limiting the ability of models to learn robust relationships between baseline cellular state and perturbation response. As a consequence, most current benchmarks evaluate few-shot settings, where perturbation responses from the target cellular context are partially available during training and models are required to generalize to unseen perturbations. The Virtual Cell Challenge 2025 (VCC25, (Y. H. Roohani et al. 2025)) followed a similar setup. Participants were provided with single-cell Perturb-seq data generated in H1 embryonic stem cells for a subset of CRISPRi perturbations and were tasked with predicting transcriptional responses for previously unseen perturbations. Importantly, this large-scale community benchmark demonstrated that relatively simple models operating on pseudo-bulk representations can outperform substantially more complex approaches, highlighting both the importance and the limitations of current perturbation-response representations and evaluation strategies.

Here, using our top-performing VCC25 modelling framework (Szalay 2025), we systematically investigated the consistency of pseudo-bulk perturbation representations across multiple Perturb-seq studies. We show that simple linear models using perturbation profiles from external Perturb-seq datasets can effectively predict responses in new cellular contexts, but that the utility of different datasets varies substantially. Unexpectedly, we found that the number of captured cells associated with a perturbation strongly influences perturbation effect magnitude and that including cell count information improves predictive performance. Systematic analysis across multiple genome-wide CRISPRi Perturb-seq studies revealed a strong relationship between perturbation effect size and the number of measured cells, which could largely be reproduced through control-cell downsampling, indicating a technical rather than biological origin. We further show that this sampling-dependent distortion reduces consistency between studies and weakens associations with downstream biological phenotypes. We introduce Sampling-Calibrated Adjustment of Perturbation Effect (SCAPE), a noise correction strategy for removing the cell count related bias, which substantially improves cross-study agreement and significantly enhances perturbation prediction performance in virtual cell models.

## Results

### 1.1 Perturb-seq data as features improve perturbation prediction in new cellular contexts

A central challenge for perturbation prediction models is few-shot context generalization, where responses to unseen perturbations are predicted in a cellular context for which a subset of perturbation responses is available for training. VCC25 adopted a similar setting, requiring participants to predict transcriptional responses to unseen CRISPRi perturbations in H1 embryonic stem cells based on a limited set of available perturbation measurements.

Current perturbation prediction models typically operate at either the single-cell (Adduri et al. 2026; Wenkel et al. 2026) or pseudo-bulk level (Csendes et al. 2025; Verma et al. 2026; Littman et al. 2025). Single-cell approaches use control-cell expression together with a perturbation representation to predict the expression state of perturbed cells, whereas pseudo-bulk approaches directly predict perturbation-level differential expression profiles. Because pseudo-bulk models operate on perturbation-response centroids rather than individual cells, they substantially reduce the number of samples learned from millions of single-cell observations to hundreds or thousands of perturbation profiles - allowing relatively simple models to achieve competitive performance in benchmark settings, including the VCC.

To investigate which perturbation representations best support cross-context generalization, we trained a simple Ridge regression model to predict pseudo-bulk differential expression (PB-DE) profiles in H1 cells using several feature types (Figure 1A, Methods). These included prior knowledge–based representations of the perturbed gene, such as Gene Ontology (GO) annotations (The Gene Ontology Consortium 2019) and protein language model embeddings (ESM2) (Lin et al. 2023), as well as low-dimensional perturbation-response representations (Methods) derived from independent Perturb-seq studies generated in HCT116, HEK293T (Huang et al. 2025), KOLF2 (Nourreddine et al. 2024), and K562 (Replogle et al. 2022) cells. In addition, we tested whether including the number of measured cells (n_cell) for each perturbation in the target H1 dataset influenced predictive performance.

**Figure 1:**
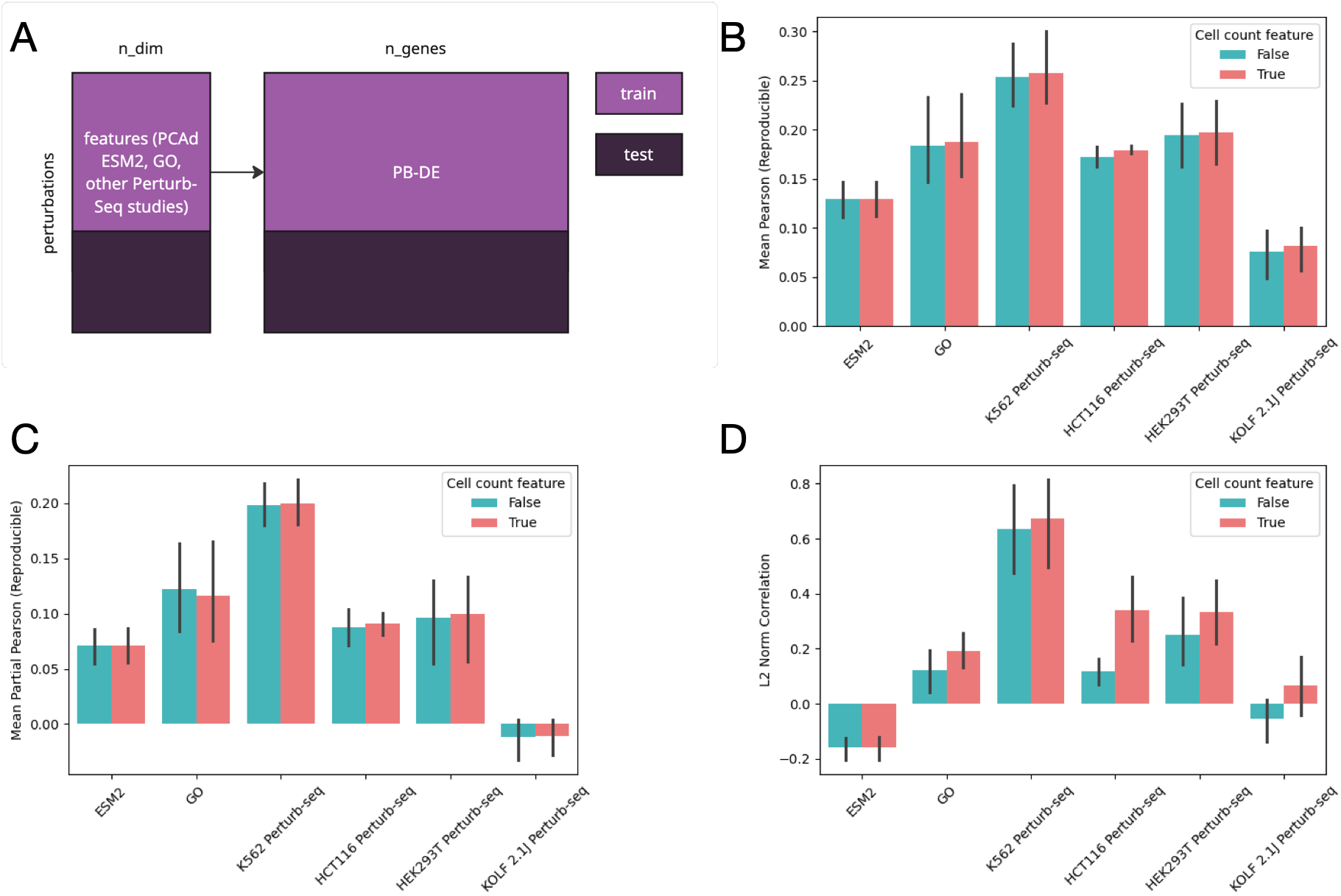
Few-shot generalization on the Virtual Cell Challenge dataset (A) Schematic representation of modelling framework (B) Mean Pearson correlation between predicted and observed PB-DE vectors for the reproducible perturbations (y axis) using different perturbation features (x axis) and including target cell count (colour code, teal / coral for False / True, respectively). (C) Mean Partial correlation (regressing out train mean) between predicted and observed PB-DE vectors for the reproducible perturbations (y axis) using different perturbation features (x axis) and including target cell count (colour code, teal / coral for False / True, respectively). (D) L2 norm correlation between predicted and observed PB-DE vectors (y axis) using different perturbation features (x axis) and including target cell count (colour code, teal / coral for False / True, respectively).

We evaluated model performance using three complementary metrics reflecting distinct properties of perturbation-response profiles: (i) Pearson delta for technically reproducible perturbations (Methods), measuring agreement in the direction of gene expression changes (Figure 1B), (ii) partial correlation, measuring directional agreement over trivial biases (Methods, Figure 1C), and (iii) correlation of PB-DE L2 norms, capturing agreement in perturbation effect size (Figure 1D). Genome-wide screens are dominated by perturbations with weak, noisy transcriptional responses. Directional metrics computed over all perturbations would therefore penalize models for failing to reproduce noise, so we assess direction only on technically reproducible perturbations and evaluate effect size as a separate metric (Methods).

Across all metrics, perturbation representations derived from external Perturb-seq datasets consistently outperformed protein language model (ESM2) and prior knowledge–based (GO) representations. Among these, K562-derived perturbation features achieved the strongest performance, outperforming other Perturb-seq feature sets, including KOLF2-derived representations despite the closer developmental similarity of KOLF2 to the H1 embryonic stem cell context (Figure 1B). These findings suggest that transferability of perturbation-response representations across datasets is not trivially explained by expected biological similarity.

Unexpectedly, incorporating n_cell as an additional feature improved predictive performance, particularly for perturbation magnitude (L2 norm correlation, Figure 1D). Because cell count is not expected to directly encode perturbation biology, this observation suggested that technical properties of perturbation-response estimation may contribute to apparent model performance. Together with the variable transferability of external Perturb-seq datasets, these findings motivated a systematic analysis of perturbation effect consistency across studies.

### 1.2 Cross-study reproducibility of perturbation responses reveals cell count as confounder

To assess the consistency of perturbation-response representations across studies, we systematically analyzed seven recent CRISPRi Perturb-seq datasets spanning multiple cell types and laboratories (Table 1). For each perturbation, we quantified three complementary properties: (i) the direction of perturbation-induced transcriptional changes using Pearson correlation between pseudo-bulk differential expression (PB-DE) vectors, (ii) perturbation effect magnitude using the L2 norm of PB-DE profiles, and (iii) the number of measured cells per perturbation (n_cell).

**Table1:** Used Perturb-seq studies.

| Dataset | Cell line | Laboratory | # of perturbations | Citation |
|---|---|---|---|---|
| K562 GWPS | K562 leukaemia | Weissman | 9866 | (Replogle et al. 2022) |
| K562 essential | K562 leukaemia | Weissman | 2057 | (Replogle et al. 2022) |
| RPE1 essential | RPE1 epithelial | Weissman | 2393 | (Replogle et al. 2022) |
| Jurkat essential | Jurkat leukaemia | Weissman | 2393 | (Nadig et al. 2024) |
| HEPG2 essential | HEPG2 liver | Weissman | 2393 | (Nadig et al. 2024) |
| HCT116 GWPS | HCT116 colon carcinoma | Xaira | 18293 | (Huang et al. 2025) |
| HEK293T GWPS | HEK293 embryonic kidney | Xaira | 18311 | (Huang et al. 2025) |

We first asked whether perturbation responses are reproducible across studies. First, we split the perturbation into technically reproducible and non-reproducible groups (Methods). Across technically reproducible (“strong”) perturbations (Methods), PB-DE vectors showed moderate agreement in direction between independent datasets, frequently exceeding Pearson correlation values of 0.4 (Figure 2A). For the non-reproducible samples, the PB-DE vectors are much less aligned (median 0.05 - 0.2) as these perturbation profiles have lower magnitude and relatively more noise. In contrast to directional reproducibility, perturbation effect magnitude showed substantially lower consistency across studies. Cross-study correlations of PB-DE L2 norms were high primarily for experiments generated within the same laboratory but markedly weaker between laboratories (Figure 2B). Interestingly, cross-study correlations of log10-transformed cell counts per perturbation showed a similar pattern, with strong same-laboratory agreement and weaker reproducibility across laboratories (Figure 2C). The similarity between these patterns suggested that perturbation effect magnitude and cell count may be systematically related.

**Figure 2:**
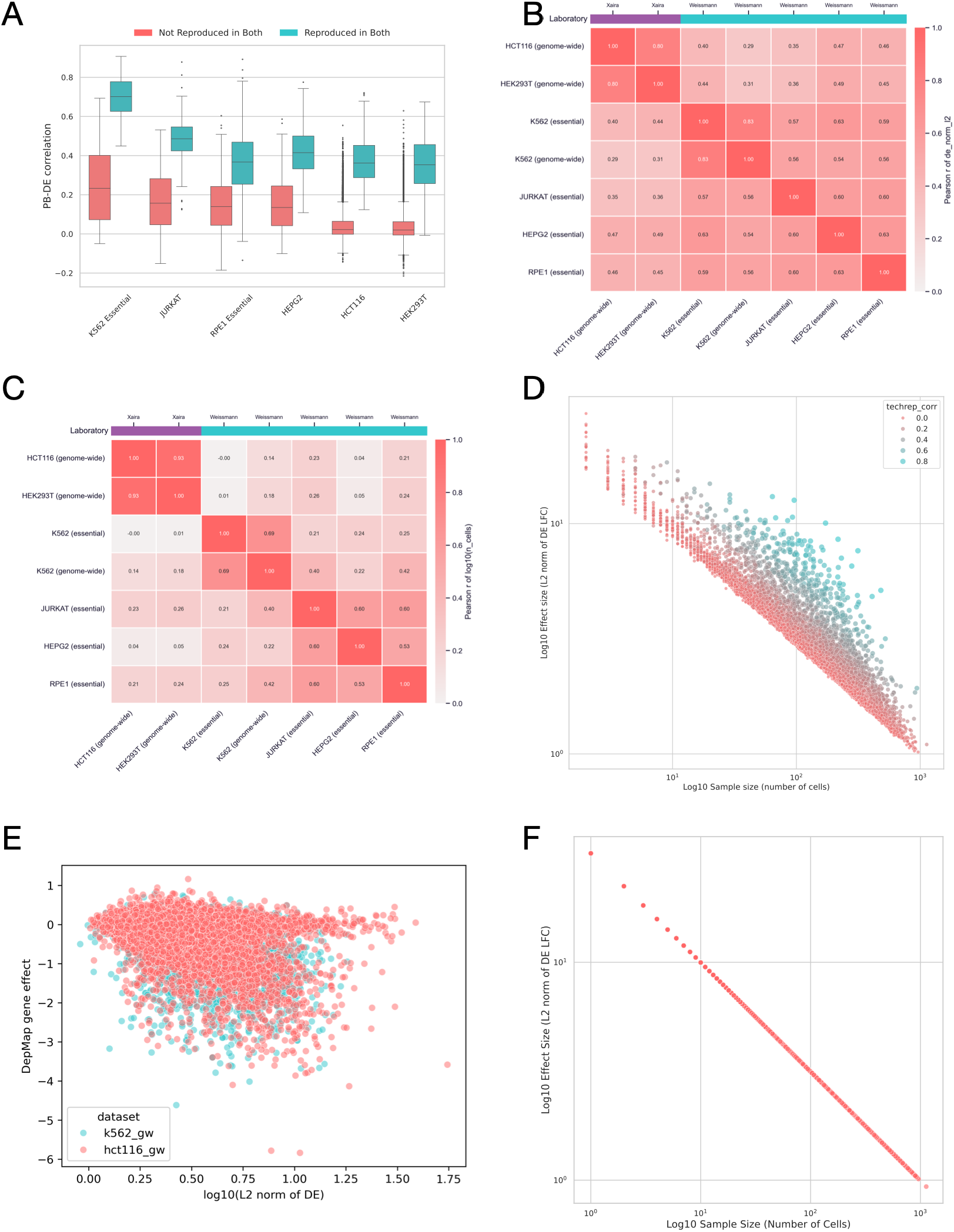
Effect size - cell count relationship (A) Pearson correlation (y axis) between the PB-DE vectors of the K562 genome wide Perturb-Seq screen and different other screens (x axis). Values are shown for technically reproducible (Pearson correlation between technical replicas > 0.4) / non-reproducible perturbations (colour code). (B) Correlation heatmap for perturbation effect sizes (L2 norm) across the analysed studies. (C) Correlation heatmap for log10 cell counts across the analysed studies. (D) Association between log10 cell count (x axis) and perturbation effect size (log10 L2 norm, y axis) in the HCT-116 cell line. Colour code represents technical reproducibility. (E) Association between perturbation effect size (log10 L2 norm, x axis) and DepMap gene essentiality scores (y axis) for the two cell lines with genome wide perturb-seq (colour code). (F) Association between log10 cell count (x axis) and perturbation effect size (log10 L2 norm, y axis) in the HCT-116 cell line for downsampled control cells.

We therefore directly investigated the relationship between perturbation magnitude and cell count. Across datasets, log10(n_cell) and log10(L2 norm) exhibited a strong inverse relationship, with weak (low technical reproducibility) perturbations forming an approximately linear trend and strong (highly reproducible) perturbations deviating upward from this baseline (Figure 2D). The energy distance (E-distance; (Peidli et al. 2024)), which quantifies the difference between the single-cell distributions of perturbed and control cells (Methods), showed the same inverse relationship with cell count. In all seven screens, weak perturbations formed an approximately linear trend with log10(n_cell), and Pearson correlations between log10(n_cell) and log10(E-distance) ranged from −0.79 to −0.01 (Supplementary Figure 1).

One possible explanation for this observation is biological fitness: perturbations that strongly alter transcriptional state may reduce cellular proliferation or viability, resulting in fewer measured cells (Szalai et al. 2019). In fact, Replogle et al. (2022) “overrepresented constructs that caused strong growth defects”, “to avoid low representation of sgRNAs targeting essential genes”-

To assess this phenomenon, we compared perturbation effect size against independent measures of gene fitness derived from DepMap gene effect scores (Arafeh et al. 2025). While some relationship between perturbation strength and gene essentiality may be expected, we observed only moderate associations between DepMap scores and PB-DE effect size (Pearson correlation r=-0.34), using the genome wide Perturb-seq studies (Figure 2E). Importantly, downsampling control (non-perturbed) cells, and calculating PB-DE for the downsampled cell population, reproduced the same inverse relationship between cell count and perturbation effect size (Figure 2F), demonstrating that sampling effects can capture the observed trend. Together, these findings suggest that the observed relationship between perturbation magnitude and cell count cannot be explained solely by biological fitness effects and is substantially influenced by technical sampling bias.

### 1.3 SCAPE correction improves perturbation-response consistency

Motivated by the observed relationship between perturbation magnitude and cell count, we next sought to correct for this sampling-dependent bias. We developed Sampling-Calibrated Adjustment of Perturbation Effects (SCAPE), a statistical normalization method based on the relationship between log10-transformed cell count and perturbation magnitude estimated from control-cell downsampling experiments (Figure 3A).

**Figure 3:**
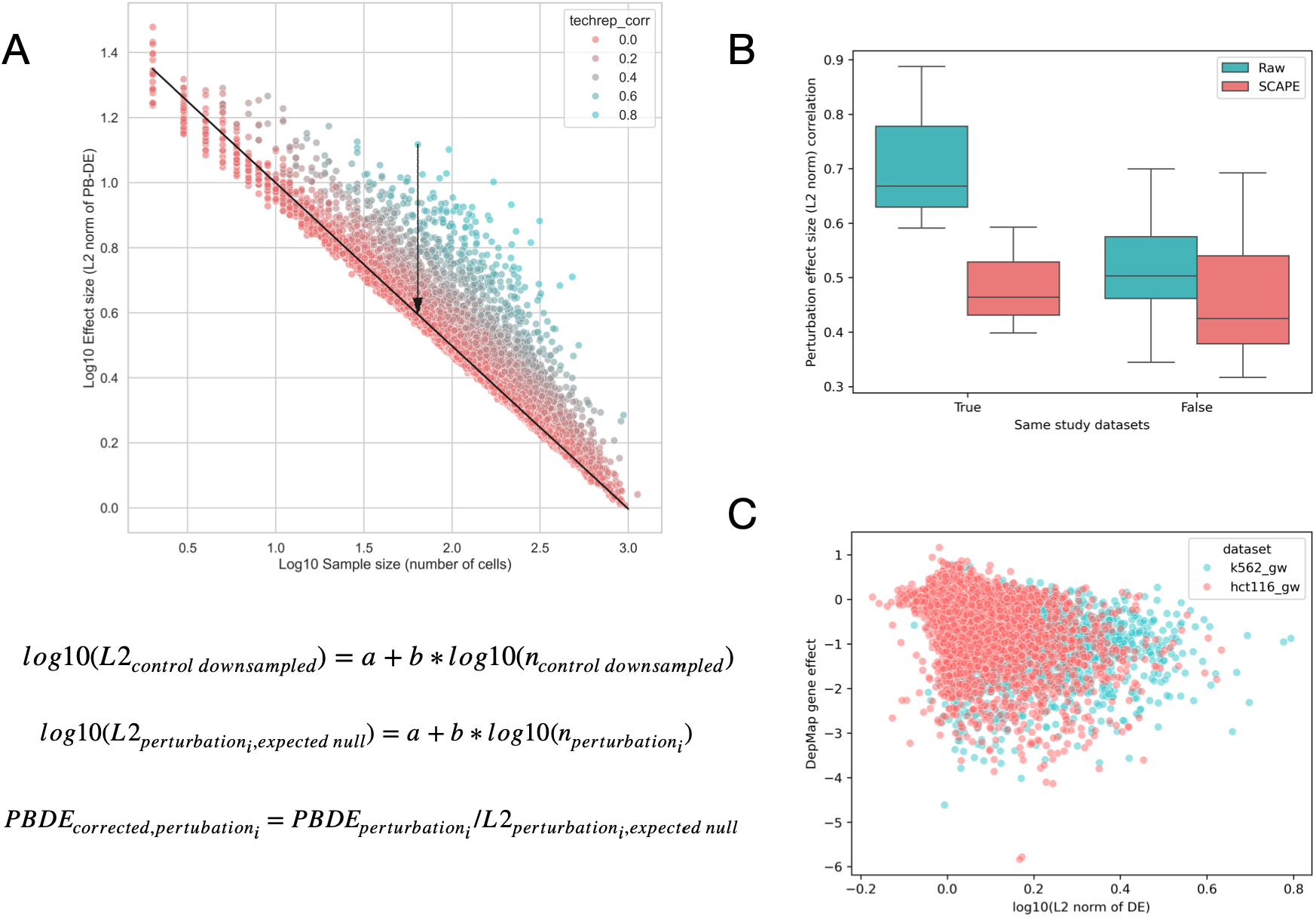
SCAPE correction improves perturbation-response consistency (A) SCAPE normalization: linear regression model was fitted on the (log10) n_cell (x axis) - L2 norm (y axis) relationship of the downsampled control cells (black line). For each perturbation (data points) the expected null L2 norm was calculated (dashed arrow) using this linear model. The corrected PB-DE vector was calculated by dividing the PB-DE vector by the expected null L2 norm. (B) SCAPE correction decreases inflated L2 norm correlation between same study datasets. L2 norm correlation (y axis) was calculated between same/different study (x axis) datasets, before and after SCAPE normalization (colour code). (C) Association between perturbation effect size (log10 L2 norm, x axis) and DepMap gene essentiality scores (y axis) for the two cell lines with genome wide perturb-seq (colour code), after SCAPE correction.

Specifically, we fit a linear regression model to the log10(n_cell)–log10(L2 norm) relationship of downsampled control cells and used this model to estimate the expected perturbation effect size given the observed number of cells. Each PB-DE profile was subsequently rescaled relative to its expected effect size (Methods), thereby correcting for the cell count–dependent inflation of weak perturbation effects while preserving relative differences among stronger perturbations.

Following correction, perturbation magnitudes showed improved consistency across independent Perturb-seq studies. In particular, SCAPE normalization removed the previously observed lab same-study driven cross-dataset L2 similarity, mostly by significantly decreasing the correlation between datasets coming from the same lab (2 way ANOVA p value=0.037 for interaction, Figure 3B). Moreover, corrected perturbation magnitudes exhibited stronger agreement with independent DepMap gene effect measurements (changing the correlation from -0.34 to -0.5, Figure 3C), supporting the biological validity of the normalization procedure.

Another beneficial feature of SCAPE is that the corrected effect sizes are well aligned to their corresponding technical reproducibility. Specifically, they correlate between 0.83 and 0.94 across datasets, compared to 0.20-0.65 for raw effect sizes (Supplementary Figure 2). Thus, using SCAPE, larger effect sizes are more reproducible which is a reasonable expectation for capturing the strength of transcriptional response. To validate whether SCAPE alters cell state in undesired ways, we compared the raw and SCAPE corrected pseudobulks of all datasets. Pseudo-bulk profiles reconstructed from SCAPE-corrected PB-DE remained within the expression space of their cell line (Supplementary Figure 3), indicating that SCAPE does not overshoot when magnifying strong perturbations.

Together, these results indicate that a substantial component of perturbation effect magnitude variability arises from sampling-dependent technical bias and that simple normalization improves both cross-study comparability and correspondence with downstream biological phenotypes.

### 1.4 SCAPE correction improves prediction performance of Virtual Cell models

Based on the increased biological signal observed in SCAPE-corrected PB-DE vectors, we next asked whether SCAPE also improves the performance of Virtual Cell models. We evaluated this in three settings: perturbation-exclusive generalization within a single cell type (PEX), multimodal training, and few-shot generalization (Figure 4A). Model performance was evaluated using the metrics described above (Section 1.1).

**Figure 4:**
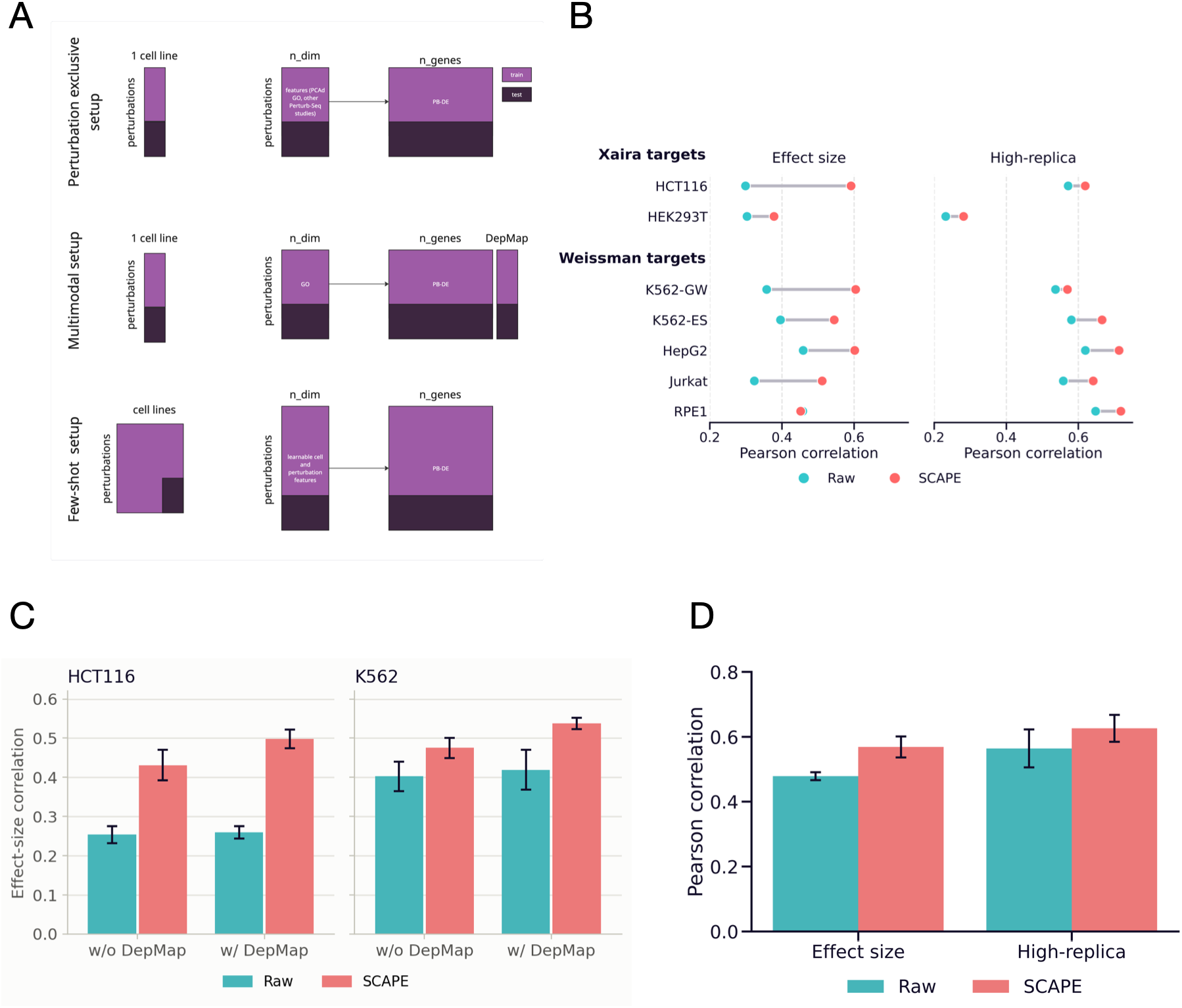
SCAPE correction improves Virtual Cell model performance. (A) Schematic representation of PEX, Multimodal and Few-shot generalization setups. (B) Perturbation-exclusive (PEX) benchmark. Ridge regression models using PB-DE profiles from a different screen as perturbation descriptors (PFDS models) were evaluated by 5-fold perturbation-level cross-validation on seven Perturb-seq screens, grouped by the laboratory of the target screen (Xaira: Huang et al., Weissman: Replogle et al. and Nadig et al.). Points show the mean over the cross-lab feature sources of each target (K562-GW for HCT116 and HEK293T, HCT116 and HEK293T for the Replogle et al. and Nadig et al. targets), each averaged over five folds, for models trained on raw (teal) or SCAPE-normalized (coral) targets and features. Left: effect-size correlation (Pearson correlation between observed and predicted PB-DE L2 norms across all test perturbations). Right: high-replica Pearson delta (mean Pearson correlation between observed and predicted PB-DE profiles of technically reproducible test perturbations, technical reproducibility ≥ 0.4). Results for every feature source, including same-lab sources and GO baselines, are shown in Supplementary Figure 4 and Supplementary Table 1 (C) Effect-size correlation of MLPs trained on PB-DE alone (w/o DepMap) or jointly with DepMap gene effect (w/ DepMap), on raw (teal) and SCAPE’d (coral) targets, in the genome-wide screens (HCT116, K562-GW). Bars: mean ± s.d. over five folds. (D) Cell context generalization benchmark. MLPs trained on K562-GW together with the HCT116 and HEK293T screens of Huang et al. were evaluated on held-out K562-GW perturbations by 5-fold cross-validation, with raw (teal) or SCAPE-normalized (coral) targets. Bars show the mean over folds and whiskers the standard deviation.

In the perturbation-exclusive (PEX) setting, perturbations within each screen (e.g., the Jurkat screen of Nadig et al.) were split into five folds to evaluate model performance on held-out perturbations (Figure 4A; Methods). We benchmarked all seven screens from Nadig et al., Replogle et al., and Huang et al., including three genome-wide screens. We trained simple multi-output Ridge regression models following an approach like our best-performing model in the VCC2025 competition. Specifically, PB-DE profiles from other Perturb-seq screens were compressed to 300 principal components and used as perturbation descriptors (PFDS models, Perturbation descriptors From Different Screens). GO-based embeddings of the perturbed genes served as a prior-knowledge reference. Unlike GO-based embeddings, PFDS descriptors provided a context-specific representation of perturbations, capturing both the experimental characteristics of the source screen and the biological context of the profiled cell type.

As described above, screens generated within the same laboratory exhibited particularly high similarity, which could largely be attributed to shared technical factors, including CRISPRi methodology, cell culture conditions, and guide sampling. To explicitly account for this potential confounding effect, rather than selecting a subset of source screens, we evaluated all available descriptor sources for each benchmark and stratified PFDS models according to whether the descriptors originated from a different laboratory (cross-lab; Xaira-derived descriptors for Weissman-lab benchmarks and vice versa) or the same laboratory (same-lab). This yielded 26 PFDS target–source configurations (12 cross-lab and 14 same-lab) and seven GO-based configurations, all evaluated on identical cross-validation folds. Figure 4B summarized the results for cross-lab configurations, while results for all configurations were presented in Supplementary Figure 4 and Supplementary Table 1.

We compared model performance using raw and SCAPE-normalized PB-DE profiles. In the latter setting, both the prediction targets and the perturbation descriptors were SCAPE-normalized for PFDS models. SCAPE-normalized PFDS models outperformed their raw counterparts across all seven benchmarks in terms of high-replica Pearson delta (Figure 4B, right panel). Across all descriptor sources, including same-lab sources (Supplementary Figure 4), high-replica Pearson delta increased in all 26 PFDS configurations and all 130 fold-level comparisons (mean correlation from 0.600 to 0.661), with comparable improvements for cross-lab (0.559 to 0.626) and same-lab (0.636 to 0.690) configurations. Partial correlation also improved in all 26 PFDS configurations (0.210 to 0.234), whereas SCAPE normalization of the prediction targets alone had a negligible effect on GO-based models (high-replica Pearson delta from 0.520 to 0.528). The benefits of SCAPE were even more pronounced for perturbation effect-size prediction (Figure 4B, left panel). Across all descriptor sources, effect-size correlation increased from 0.49 to 0.60, with improvements in 23 of 26 configurations. Notably, each model was evaluated in its respective target representation; thus, for SCAPE-normalized models, effect size corresponded to the PB-DE norm relative to the sampling-noise floor (Methods). When using cross-lab descriptors, SCAPE improved effect-size prediction in all but one benchmark. Similar improvements in directional prediction were observed when SCAPE normalization was applied only to the perturbation descriptors, while retaining raw prediction targets (Supplementary Figures 5 and 6, Supplementary Table 2). These results indicated that SCAPE-normalized perturbation descriptors captured more transferable information about transcriptional responses, even when the prediction targets remained uncorrected.

Next, we investigated whether SCAPE works in a multimodal scenario. As SCAPE strengthened the association between effect size and DepMap gene effect in the genome-wide screens (1.3), we asked whether adding viability as a training target improves effect-size prediction. In prior work, DepMap was proven to be an important perturbation feature in genetic perturbation benchmarks, encoding co-essentiality patterns useful for prediction (Verma et al. 2026; Wang et al. 2026). Here, we used DepMap as a cell context-specific training signal which guides the model to learn essentiality patterns in the specific cell lines.

We trained MLPs jointly on the PB-DE profile and the DepMap gene effect of the perturbed gene in the same cell line (Methods), with a DepMap head that reads the predicted PB-DE vector. In the two genome-wide screens (HCT116, K562-GW; Fig. 4C), SCAPE significantly improved effect-size correlation without DepMap (+0.125, 95% interval +0.080 to +0.170; HCT116 0.25 to 0.43, K562-GW 0.40 to 0.48). Adding DepMap did not significantly change it on raw targets (+0.011, −0.011 to +0.033), but significantly improved it on SCAPE’d targets (+0.065, +0.042 to +0.087; HCT116 0.43 to 0.50, K562-GW 0.48 to 0.54). The DepMap gain was therefore significantly larger on SCAPE’d targets (interaction +0.053, +0.019 to +0.088; positive in all ten folds, Supplementary Fig. 7), so that SCAPE and DepMap together improved effect-size correlation more than expected from their separate effects. The interaction was significant only in the genome-wide screens in this setup (Supplementary Fig. 7 and 8). In contrast to performance on effect size, high-replica Pearson delta, which reflects the direction of the effect, decreased significantly with DepMap on SCAPE’d targets (−0.037, −0.064 to −0.010; lower in all ten folds), but not on raw targets (−0.008, −0.057 to +0.042), and SCAPE alone did not significantly change it (+0.001, −0.030 to +0.031; Supplementary Fig. 9).

To further establish SCAPE’s benefit, we designed a benchmark on the K562-GW dataset that we split by perturbations as in the previous setting. Here, we augmented the train set by adding the 2 Xaira screens (genome-wide) resulting in 42,000 train perturbations. Notably, this is not a PEX benchmark, as 99% of the test perturbations were seen in either of the Xaira screens. We used a simple deep learning model (MLPs) with simple features (learnable cell; learnable perturbation embeddings combined with GO). Also, a sampling mechanism biased towards higher effect perturbations is used to allocate more capacity for capturing not just the effect size but also their direction (Methods). Our aim with this benchmark is to demonstrate the long-term vision of virtual cells to do representation learning on diverse datasets which we view as an open problem even today.

Using SCAPE elevates the effect size performance from 0.48 to 0.57 and also improves high-replica Pearson delta from 0.56 to 0.63 (Fig. 4D), showing its utility in benchmarks involving more data and its suitability for deep learning. As a secondary observation, we can see how a benchmark is gradually improved by more data, better representation and SCAPE. The benchmark screen’s train set (K562-GW perturbations) only scores 0.39 in effect size and improves by including the Xaira screens to 0.42 and to 0.57 by further using a fully learnable perturbation representation (Supplementary Figure 10). In high replica Pearson we saw similar changes albeit to a more limited degree. Only SCAPE’d benchmarks can improve from 0.58 to 0.63 (Supplementary Figure 11), suggesting room for improvement on direction-based metrics.

## Discussion

In this study, we investigated how technical properties of large-scale Perturb-seq experiments influence cross-study comparability, biological interpretation, and the performance of Virtual Cell models trained on these data. We identified the number of measured cells per perturbation as an important confounder of estimated perturbation effect magnitude. Perturbations represented by fewer cells systematically exhibited larger pseudo-bulk differential expression (PB-DE) norms, and study-specific cell-count patterns contributed to the high similarity of perturbation effect magnitudes observed between datasets generated within the same laboratory. We therefore developed Sampling-Calibrated Adjustment of Perturbation Effects (SCAPE), a normalization approach that calibrates perturbation magnitude against the effect expected from sampling alone. SCAPE reduced sampling-driven cross-study similarities, strengthened associations with independent DepMap gene-effect measurements, and improved perturbation-prediction performance across three modeling settings.

Our cross-dataset analysis revealed a notable difference between the reproducibility of perturbation direction and magnitude (Figure 2). PB-DE vectors showed moderate directional agreement across independent studies, particularly for technically reproducible perturbations, whereas perturbation effect magnitude was substantially more similar between experiments generated within the same laboratory. Cell-count distributions showed a similar study-specific pattern. Further analysis revealed a strong inverse relationship between the number of measured cells and perturbation effect magnitude, with perturbations represented by fewer cells tending to exhibit larger PB-DE norms.

Part of this relationship may have a biological origin. Perturbations affecting proliferation or viability may both induce strong transcriptional responses and result in fewer recovered cells. However, the association between perturbation effect magnitude and independent proliferation- and viability-related gene-effect measurements from DepMap was considerably weaker than the observed cell-count–effect-size relationship. More importantly, downsampling unperturbed control cells was sufficient to reproduce the same inverse relationship. This demonstrates that sampling alone can generate an apparent perturbation effect whose magnitude increases as the number of measured cells decreases. Thus, cell count introduces a sampling-dependent noise floor into estimates of perturbation magnitude.

This effect has important consequences for the interpretation and integration of Perturb-seq studies. Effect magnitude is frequently used to distinguish strong from weak perturbations, prioritize perturbations for downstream analyses, and compare responses across experimental conditions. Sampling-dependent inflation can therefore cause low-cell-count perturbations to appear artificially strong. Moreover, because cell-count distributions depend on experimental factors such as library design, guide representation, sequencing depth, and study composition, the resulting bias can introduce study-specific structure into perturbation effect magnitudes and complicate integration across laboratories and platforms.

To address this problem, we developed SCAPE (Figure 3). SCAPE estimates the sampling-dependent relationship between cell count and apparent perturbation magnitude by repeatedly downsampling control cells and uses this relationship to calibrate observed PB-DE effect sizes. Rather than assuming that all low-cell-count perturbations are weak, SCAPE adjusts their magnitude relative to the effect expected from sampling uncertainty. This reduced the inflated similarity of perturbation effect magnitudes between studies generated in the same laboratory and increased correspondence between Perturb-seq-derived perturbation strength and independent DepMap gene-effect measurements.

Our findings are consistent with, and complementary to, TRADE (Nadig et al. 2024), which models the distribution of true differential expression effects from per-gene fold changes and their standard errors, and which showed that conventional summaries of Perturb-seq responses conflate perturbation biology with the number of cells sampled. Both approaches rest on the same observation: the squared magnitude of an estimated expression change is the sum of the true effect and a sampling-variance term that grows as the number of cells decreases. They address this term differently. TRADE removes it by empirical Bayes deconvolution across genes and reports summaries of the true effect distribution, such as the transcriptome-wide impact (TI, the variance of the true log fold changes across genes), the effective number of differentially expressed genes and correlations corrected for attenuation. Multiplied by the number of genes, TI estimates the squared length of the true effect vector, that is, the noise-free counterpart of the PB-DE L2 norm used here. SCAPE instead divides each PB-DE vector by the norm expected from sampling alone at its cell count, estimated once per dataset from downsampled control cells. This preserves the direction of each profile and expresses its magnitude as a signal-to-noise ratio that is close to one for perturbations indistinguishable from sampling noise. TRADE is therefore better suited to estimating how large an effect is, independently of sample size. SCAPE instead gives a corrected profile for every perturbation, with its direction unchanged. This profile can be used directly as a training target or feature. SCAPE needs neither replicate batches nor a count model for each perturbation, and in effect it weights perturbations by how reliably they were measured. TRADE does not currently output corrected per-perturbation profiles. Empirical Bayes posterior means could provide them, but would shrink noisy profiles unevenly across genes and underestimate their magnitude. Comparing such shrunken profiles with SCAPE-normalized profiles as model targets is a natural next step.

Sampling-dependent distortion is also particularly relevant for perturbation-prediction models. Many current Virtual Cell models are optimized using squared-error–based objectives between predicted and observed expression or differential-expression vectors. Perturbations with large PB-DE norms can therefore contribute disproportionately to the training loss. If part of this magnitude results from sampling noise, models may be encouraged to fit technical properties of the training data rather than reproducible perturbation biology. Consistent with this interpretation, SCAPE improved predictive performance across three distinct training settings, including perturbation-exclusive and few-shot context generalization scenarios relevant to cross-context generalization (Figure 4). These results suggest that explicitly accounting for uncertainty in perturbation-level measurements can improve not only dataset harmonization but also downstream predictive modelling.

Several limitations remain. Cell count can encode genuine biological information, particularly for perturbations affecting proliferation or survival, and therefore sampling-related effects cannot always be completely separated from biological fitness effects. SCAPE primarily calibrates perturbation magnitude and does not address all sources of cross-study differences in the direction or composition of transcriptional responses. Because SCAPE applies a single null curve per dataset estimated from control cells, it assumes that perturbations do not substantially change total cell-to-cell variance, and it does not capture batch-level variance that is not shared with control cells. In addition, our analyses focus on CRISPR-based Perturb-seq datasets and pseudo-bulk differential-expression representations; determining how broadly the same sampling effects apply to chemical perturbations, other single-cell technologies, and alternative perturbation representations will require further investigation. We also saw only partial improvement in the multimodal training setup (Figure 4C), suggesting possible further improvement of multimodal harmonization beside SCAPE.

In summary, we identify cell number as a major determinant of estimated perturbation effect magnitude in Perturb-seq studies and show that sampling alone can reproduce this relationship. SCAPE provides a simple way to calibrate perturbation effects against this sampling-dependent noise floor, improving both cross-study consistency and Virtual Cell model performance, especially in the case of genome-wide perturbation studies with lower cell counts per perturbation. More broadly, our results highlight that the very large number of cells generated by modern Perturb-seq experiments does not eliminate sampling uncertainty at the perturbation level. Explicitly modeling this uncertainty may therefore be important for building increasingly accurate and transferable Virtual Cell models.

## Methods

### Evaluation metrics

#### Rationale

Genome-wide screens are dominated by perturbations with weak transcriptional responses, whose PB-DE profiles are small in magnitude and dominated by sampling noise. Directional metrics computed over all perturbations, such as Pearson delta, would therefore penalize models for not reproducing noise. We instead used a tiered evaluation: a magnitude metric over all test perturbations, and directional metrics on technically reproducible perturbations. This follows common practice in Perturb-seq analysis, where perturbations are first stratified into responders and non-responders and only the responders are examined for detailed transcriptional patterns (Replogle et al., 2022).

#### Technical reproducibility

For each perturbation, cells were randomly split into two halves. A PB-DE profile was computed for each half against the full control profile, and the Pearson correlation between the two half-profiles was averaged over five random splits.Perturbations with a technical reproducibility of at least 0.4 were considered technically reproducible.

For each test perturbation *p*, let *d_p_* be the observed and *d̂_p_* the predicted PB-DE profile.

#### Effect-size correlation

The Pearson correlation between observed and predicted L2 norms across all test perturbations.

#### Pearson delta (technically reproducible perturbations)

The Pearson correlation between *d_p_* and *d̂_p_* across genes, averaged over technically reproducible test perturbations.

#### Partial correlation

Perturbation responses within a cell type share a common component, so a model can reach a high Pearson delta just by predicting the average response. To remove this, we computed the mean training-set PB-DE profile of the same cell type, *d̅_t_rain*. After centering each vector across genes, we regressed it out of both *d_p_* and *d̂_p_* by least squares across genes, then computed the Pearson correlation between the residuals. The metric is the mean over all test perturbations.

#### Energy distance

For each screen, the difference between the cells of each perturbation and the non-targeting control cells was quantified with the E-distance. Expression was restricted to the shared gene panel, and only perturbations with at least 50 cells were included. Counts were library-size normalized and log1p-transformed, and E-distances were computed from Euclidean distances on the first 50 principal components of 2,000 highly variable genes (Wolf et al. 2018). We used the original two-sample definition of the E-distance, in which within-group distances are averaged over all pairs of cells (sample_correct=False). The two Huang et al. screens, which are too large for the package, were processed with an equivalent chunked implementation using 50,000 randomly selected control cells.

### Pseudo-bulk profiles and SCAPE normalization

#### Pseudo-bulk differential expression

For each dataset, expression was restricted to a panel of genes shared across all datasets, normalized to 10^4^ counts per cell and log1p-transformed. The pseudo-bulk profile of a condition is the mean expression vector of its cells, and the PB-DE profile of perturbation *p* is the difference

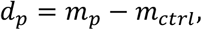

where *m_p_* is the mean over the *n_p_* cells assigned to perturbation *p* and *m_ctrl_* is the mean over all *n_ctrl_* non-targeting control cells of the same dataset.

#### Sampling noise in PB-DE magnitudes

Assuming that cells are independent draws from populations with means *μ_p_*, *μ_ctrl_* and covariance matrices ∑*_p_*, ∑*_ctrl_*, and that perturbed and control cells are sampled independently of each other, the PB-DE vector *d_p_* is an unbiased estimate of the true effect *δ_p_* = *μ_p_* − *μ_ctrl_*, but its squared L2 norm is not:

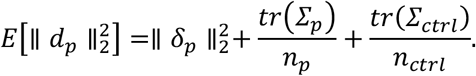

Because control pools are much larger than per-perturbation cell counts, the last term is negligible. For a perturbation with zero true effect (*δ_p_* = 0), the root-mean-square norm is 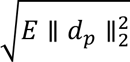 therefore approximately 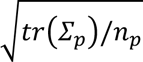. By Jensen’s inequality the expected norm *E* ∥ *d_p_* ∥_2_ is slightly smaller, but because the norm of a high-dimensional sampling-noise vector concentrates around its root-mean-square value, 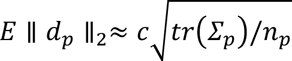 with a constant *c* ≤ 1 that is close to one and does not depend on *n_p_*. The expected null norm therefore appears as a straight line with slope −0.5 in log–log space (derivation in Supplementary Note 1).

#### Null-curve estimation

For each dataset, we drew *n* control cells without replacement, for *n* ∈ {2,4,8, …, 8192} (powers of two not exceeding the control pool size), with 15 replicates per *n*. For each draw, we computed the L2 norm of the difference between the subsample mean and the full control mean, and averaged the norms across replicates to obtain *s*^_^(*n*). We then fitted the ordinary least-squares regression

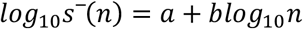

separately for each dataset.

#### SCAPE normalization

Each PB-DE profile was divided by the null norm predicted for its cell count:

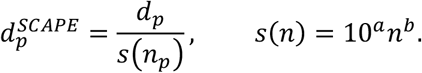

This preserves the direction of each profile and expresses its magnitude relative to the sampling noise expected at its cell count, so that perturbations indistinguishable from sampling noise have magnitudes close to one (see Supplementary Note 1 for its interpretation as a signal-to-noise ratio). In the virtual cell experiments in which PB-DE profiles from a different screen served as perturbation features (PFDS models; see Results), both the target dataset and the feature dataset were corrected, each with its own null curve.

### Perturbation-exclusive (PEX) benchmark

#### Overview

The PEX benchmark measures how well a model predicts the PB-DE profiles of perturbations that were never seen during training, within a single screen. For each target screen, we trained multi-output Ridge regression models that map a perturbation descriptor to the PB-DE profile of the perturbation and evaluated them by 5-fold perturbation-level cross-validation. We varied three factors in a full factorial design: (i) the source of the perturbation descriptor (PB-DE profiles of another screen, or GO), (ii) the representation of the target PB-DE profiles (raw or SCAPE-normalized) and (iii) the representation of the PB-DE-derived descriptors (raw or SCAPE-normalized).

#### Input data

The benchmark was built from the processed pseudo-bulk outputs of all seven screens (Table 1, see Pseudo-bulk profiles and SCAPE normalization). Each screen contributes one PB-DE profile d_p_ per perturbed gene (perturbations were identified by the targeted gene symbol), together with its number of assigned cells n_p_, its technical reproducibility and the null norm s(n_p_) predicted by the null curve of that screen. No minimum cell-count filter was applied. All screens were restricted to the same gene panel, so targets and descriptors share an identical gene order. To prevent the model from being rewarded for predicting the knockdown itself, the entry of the perturbed gene was set to zero in every target PB-DE profile before any further processing (perturbations whose target gene is not on the panel were left unchanged).

#### Target screens and feature sources

We defined two benchmark families. For the four essential-scale targets (K562-ES, RPE1, HepG2 and Jurkat), the candidate PFDS sources were the two genome-wide Huang et al. screens (HCT116 and HEK293T) and the other three essential-scale screens. For the three genome-wide targets (K562-GW, HCT116 and HEK293T), the candidate sources were the other genome-wide screens. A screen was never used as a feature source for itself, and K562-ES and K562-GW were never used as features for one another, so that no target was paired with a feature screen from the same cell line. Sources were classified as cross-lab when target and source originate from different laboratories (Huang et al. versus Replogle et al. and Nadig et al., the latter two both from the Weissman laboratory) and as same-lab otherwise. This yielded 26 PFDS target–source configurations (12 cross-lab and 14 same-lab, with only cross-lab sources for K562-GW) and one GO configuration per target (Supplementary Table 1).

For each target, the benchmark perturbation set was the intersection of the perturbations present in the target screen, in the GO embedding and in every PFDS source of the target’s benchmark family. All feature sources of a target were therefore evaluated on exactly the same perturbations and folds, which makes them directly comparable. This resulted in 1,944 perturbations for each essential-scale target and 9,444 for each genome-wide target, of which 557 to 1,215 and 425 to 750, respectively, were technically reproducible (technical reproducibility ≥ 0.4, Supplementary Table 1).

### Perturbation descriptors

#### PFDS descriptors

For each target and feature source, we took the PB-DE matrix of the source screen, restricted to the benchmark perturbations of the target and the common gene panel (perturbations × genes), and reduced it to 300 dimensions by principal component analysis (PCA, scikit-learn, mean-centred, unscaled, fixed random state). PCA was fitted separately for every target × source × representation combination, on all benchmark perturbations of the target, including those held out in a given fold. This step is unsupervised and uses only the source screen, never the PB-DE profiles of the target, so it does not leak target information. It corresponds to the realistic setting in which descriptors of the test perturbations are available at prediction time. Unlike in the target profiles, the entry of the perturbed gene was not set to zero in the source profiles, because it reflects the knockdown in the other screen and contains no information about the target profiles. For SCAPE descriptors, each source PB-DE profile was SCAPE-normalized (see below) before PCA. For raw descriptors, the unscaled profiles were used.

#### GO descriptors

As a prior-knowledge reference, the perturbed gene was represented by a word2vec embedding derived from its Gene Ontology annotations. GO descriptors do not depend on PB-DE data and are therefore identical in the raw and SCAPE conditions.

#### Target representations

Raw targets were the PB-DE profiles d_p_ (with the perturbed gene set to zero). For SCAPE targets, each profile was divided by the null norm predicted from its cell count by the null curve of the target screen, d_p_/s_target_(n_p_). SCAPE descriptors were obtained in the same way using the null curve of the source screen, s_source_(n_p_). Because the null norm depends only on n_p_, setting the perturbed gene to zero does not affect the normalization factor.

#### Cross-validation

The benchmark perturbations of each target were randomly permuted and split into five folds of near-equal size (388 or 389 test perturbations per fold for essential-scale targets and 1,888 or 1,889 for genome-wide targets). Each fold served once as the test set, with the remaining four folds as the training set, so that no perturbation appears in both training and test data. The fold assignment of a target was identical across all feature sources, target and descriptor representations, which allows paired comparisons between all conditions. No validation split or hyperparameter tuning was used.

#### Model

For each combination of target, feature source, target representation, descriptor representation and fold, we fitted a multi-output Ridge regression model (scikit-learn Ridge, regularization strength α = 1.0, with intercept and without feature standardization) on the training perturbations, mapping the descriptor x_p_ to the target PB-DE profile across all genes jointly. Control expression was not used as input, because a single control pseudo-bulk profile is shared by all perturbations of a screen and therefore carries no perturbation-specific information. The fitted model predicted the PB-DE profiles of the held-out perturbations in the representation of its training target. In total, the benchmark comprised 590 models (4 targets × 11 descriptor variants × 2 target representations × 5 folds for the essential-scale family and 3 × 5 × 2 × 5 for the genome-wide family).

#### Evaluation

Each model was evaluated on its held-out fold with the metrics described above (Evaluation metrics): effect-size correlation across all test perturbations, Pearson delta across technically reproducible test perturbations, defined here as technical reproducibility ≥ 0.4 (high-replica Pearson delta), and partial correlation, using the mean PB-DE profile of the training perturbations of the same fold and representation. Metrics were computed in the representation of the model’s target, i.e. SCAPE-normalized predictions were compared with SCAPE-normalized observations. Pearson-based directional metrics are invariant to rescaling individual observed profiles, so the observed directions and the set of technically reproducible perturbations are the same for raw and SCAPE models and only the predictions differ. The effect-size correlation, in contrast, refers to raw L2 norms for raw models and to SCAPE-normalized norms, i.e. effect size relative to the sampling-noise floor, for SCAPE models.

#### Comparisons

Our primary comparison was between matched representations: raw targets with raw descriptors (Raw) versus SCAPE targets with SCAPE descriptors (SCAPE), and for GO models, raw versus SCAPE targets. For each configuration, metrics were averaged over the five folds, and the improvement was defined as Δ = SCAPE − Raw. We report the mean of Δ and the number of configurations and folds in which Δ was positive. Figure 4B shows per-target means over the cross-lab PFDS sources. Results for every source, including same-lab sources and GO, are shown in Supplementary Figure 4 and Supplementary Table 1, and no source was excluded based on performance. The same procedure was used to summarize the factorial combinations (Supplementary Figure 5).

#### Factorial contrasts

To separate the effects of normalizing descriptors and targets, we compared descriptor representations within each target representation (raw versus SCAPE descriptors with raw targets, and raw versus SCAPE descriptors with SCAPE targets) and target representations within each descriptor representation, summarized in the same way, separately for all, cross-lab and same-lab configurations. Contrasts within a target representation compare models against identical observed profiles and are therefore unaffected by the representation-dependent definition of effect size. For each configuration, we also recorded which of the four combinations performed best. GO models were excluded from these contrasts, as their descriptors do not depend on the normalization.

### VCC 2025 Benchmark

VCC 2025 benchmark was performed similarly to the Perturbation Exclusive Benchmark, using the VCC 25 train dataset.

### DepMap gene effect multimodal training

#### Data

We used the HCT116, K562-GW, Jurkat and HepG2 screens, keeping perturbations with a GO embedding and a DepMap CRISPR gene effect (release 26Q1) in the matching cell line (17,551, 9,285, 2,232 and 2,232 perturbations). Targets were raw or SCAPE’d PB-DE profiles over 6,408 genes, with the entry of the perturbed gene itself set to zero. The only model input was the GO word2vec embedding of the perturbed gene. HCT116 and K562-GW are genome-wide screens; Jurkat and HepG2 are essential-gene screens.

#### Cross-validation

Perturbed genes were split into five folds, with 10% of the training genes held out for validation, identically for raw and SCAPE’d targets. Since DepMap scores are available for virtually all genes, the DepMap scores of validation and test genes were also used for training: these genes were added as DepMap-only rows, for which only the DepMap loss was computed and the PB-DE loss was masked. Thus, the model was trained on the DepMap score of every gene it was evaluated on, but never on the PB-DE profile of a validation or test gene.

#### Model and training

The PB-DE model is an MLP (512-256-128, GELU, layer norm, dropout 0.1) with a linear readout. For multimodal training (Fig. 4C), a second MLP (64-64-1) predicts the gene effect from the full predicted PB-DE vector. Both tasks used the MSE loss, L = L_PB-DE + λ · L_DepMap with λ = 10⁻³. Models were trained with AdamW (learning rate 10⁻⁴, batch size 64) for 500 epochs, with one training run per fold. The epoch with the highest effect-size correlation (L2) on the validation genes was selected, and the test metrics of that epoch are reported. Metrics are as described above, with technically reproducible perturbations defined by a technical reproducibility of at least 0.4.

#### Effect estimation

We estimated the effect of SCAPE (the metric on SCAPE’d minus raw targets, for models trained without DepMap) and the effect of DepMap (the metric of the model trained with DepMap minus that of the model trained without), the latter separately for raw and SCAPE’d targets. We define synergy between SCAPE and DepMap as a DepMap gain that is larger on SCAPE’d than on raw targets, and quantify it as the interaction, the DepMap gain on SCAPE’d targets minus the DepMap gain on raw targets. The interaction is zero if the effects of SCAPE and DepMap are additive, positive if the two together improve the metric more than the sum of their separate effects (synergy), and negative if they improve it less. All effects were computed per cell line and fold and pooled over folds and cell lines (n = 10 per screen type; n = 20 over all four screens), with 95% t-intervals. As folds share training data, the variance of a cell line’s fold mean was set to s²(1/5 + n_test/n_train) with n_test/n_train = 0.20/0.72 (Nadeau and Bengio 2003), and an effect is called significant if its 95% interval excludes zero.

### Cell context generalization benchmark

#### Overview

The cell context generalization benchmark measures how well a model trained on several screens predicts the PB-DE profiles of held-out perturbations in a target screen when the same perturbations may have been measured in other cell lines. The target screen was the genome-wide K562 screen (K562-GW; Replogle et al., 2022). Its perturbations were split into training, validation and test sets by 5-fold perturbation-level cross-validation, and the training set was augmented with all perturbations of the two genome-wide Huang et al. screens (HCT116 and HEK293T). Unlike in the PEX benchmark, test perturbations were therefore not removed from the other screens. About 99% of them were measured in at least one of the two additional screens, so the task is to transfer a perturbation’s response from other cell lines to K562, using the remaining K562-GW perturbations to learn the K562 context. We trained multilayer perceptrons (MLPs) with learnable cell-line and perturbation embeddings and compared models trained on raw and SCAPE-normalized PB-DE profiles.

#### Input data

The benchmark was built from the processed pseudo-bulk outputs of the three genome-wide screens (Table 1, see Pseudo-bulk profiles and SCAPE normalization). Each screen contributes one PB-DE profile *d_p_* per perturbed gene, together with its number of assigned cells *n_p_*, its technical reproducibility and the null norm *s*(*n_p_*) predicted by the null curve of that screen. No minimum cell-count filter was applied. All screens were restricted to the shared gene panel, so all profiles have an identical gene order. Perturbations whose target gene has no GO embedding (see Model) were removed from all three screens. As in the PEX benchmark, the entry of the perturbed gene was set to zero in every PB-DE profile, in the target and in the additional screens. This resulted in 9,568 K562-GW, 17,882 HCT116 and 17,900 HEK293T perturbations, measured on 6,408 genes.

#### Training, validation and test splits

The K562-GW perturbations were randomly permuted (fixed random seed) and split into five folds of near-equal size. Each fold served once as the test set. Of the perturbations in the remaining four folds, 20% were randomly selected as the validation set, used only for epoch selection (see Model selection and ensembling), and the rest formed the K562-GW training set. Validation and test sets contained only K562-GW profiles. The training set additionally contained all HCT116 and HEK293T profiles, irrespective of fold, which gave about 42,000 training profiles per fold. Within K562-GW, no perturbation appeared in more than one of the training, validation and test sets, and every perturbation was tested exactly once across the five folds. The fold assignment was identical for all model variants and target representations, which allows paired comparisons between them.

#### Target representations

Raw targets were the PB-DE profiles *d_p_* (with the perturbed gene set to zero). For SCAPE targets, each profile was divided by the null norm predicted from its cell count by the null curve of its own screen, *d_p_*/*s*(*n_p_*), so that K562-GW, HCT116 and HEK293T profiles were each normalized with their own null curve. In SCAPE models, all training, validation and test profiles were SCAPE-normalized.

#### Model

Each training example is a pair of a cell line (screen) and a perturbation, and the model predicts the PB-DE profile of that perturbation in that cell line across all genes jointly. The cell line was represented by a learnable 256-dimensional embedding, one per screen. The perturbation was represented either by the GO descriptor of the perturbed gene (the 100-dimensional word2vec embedding of its Gene Ontology annotations, as in the PEX benchmark), which is fixed, or by the sum of a learnable 256-dimensional perturbation embedding and a learnable linear projection (without bias) of the GO descriptor to 256 dimensions. The vocabulary of learnable perturbation embeddings was built from the training set of each fold. A test perturbation therefore received a learned embedding only if it was present in one of the additional screens, where its embedding was trained on its HCT116 or HEK293T profiles. Test perturbations absent from all training data were mapped to a shared padding embedding fixed at zero, so their representation reduces to the projected GO descriptor.

The cell-line and perturbation features were concatenated, passed through dropout (rate 0.1) and fed into an MLP with two hidden layers of 256 units, GELU activations and dropout (rate 0.1) after each hidden layer, followed by a linear output layer with one unit per gene. Linear-layer weights were initialized from a normal distribution with standard deviation 0.002, and biases were initialized to zero.

#### Loss function

For perturbation *p* with observed target profile *y_p_* and predicted profile *ŷ_p_*, the loss was

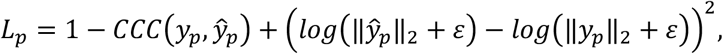

with *ε* = 10^−8^, averaged over the perturbations of a batch. CCC is Lin’s concordance correlation coefficient computed across genes,

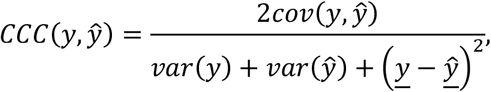

where *y̲* and *ŷ̲* are the means across genes. The first term rewards agreement in both the direction and the scale of the predicted profile. The second term matches the L2 norm of the prediction to that of the target on a logarithmic scale, so that magnitude errors are penalized in relative rather than absolute terms and strong perturbations do not dominate the loss. Both terms had weight one.

#### Effect-size sampling

Genome-wide screens are dominated by perturbations with weak responses. To allocate more model capacity to strong perturbations, training examples were drawn with replacement with probabilities that increase with effect size. For each training profile, the effect size *e_p_* was the L2 norm of the profile in the model’s target representation (‖*d_p_*‖_2_ for raw models and ‖*d_p_*‖_2_/*s*(*n_p_*) for SCAPE models), computed before the perturbed gene was set to zero. The values *log*(1 + *e_p_*) were robustly standardized by subtracting their median and dividing by 1.4826 times their median absolute deviation, and clipped to [−5, 5]. The resulting scores *z_p_* were converted into sampling probabilities

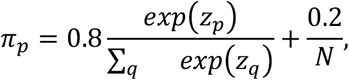

where *N* is the number of training profiles and the sum runs over all of them. The uniform component keeps weak perturbations sampleable. Probabilities were computed over the pooled training set of all three screens, and each epoch drew *N* profiles. We also trained every variant with uniform sampling (Supplementary Figure 10).

#### Training

Models were trained with the Adam optimizer for 150 epochs with batch size 256 and bfloat16 mixed precision. The learning rate was increased linearly from 10^−6^ to 10^−3^ over the first 10% of training steps and kept constant afterwards. No weight decay or gradient clipping was used. One model was trained per fold, variant and target representation.

#### Model selection and ensembling

After every epoch, the model predicted the validation and test profiles. For each fold, epochs were ranked on the validation set by three metrics: effect-size correlation, high-replica Pearson delta and Pearson delta averaged over all validation perturbations with technical reproducibility as weights. The high-replica Pearson delta used the same technical-reproducibility cutoff as the evaluation (see Evaluation). The five epochs with the best average rank were selected, their test predictions were averaged element-wise, and the averaged prediction was evaluated. The test set was not used for model selection.

#### Evaluation

Each model was evaluated on the K562-GW test perturbations of its fold with the metrics described above (Evaluation metrics): effect-size correlation across all test perturbations, Pearson delta across technically reproducible test perturbations, defined here as technical reproducibility ≥ 0.6 (high-replica Pearson delta), and partial correlation. For partial correlation, the mean profile was computed from the K562-GW training perturbations of the same fold and representation only, excluding the HCT116 and HEK293T profiles, so that the metric removes the shared response of K562 cells rather than a mixture across cell lines. As in the PEX benchmark, metrics were computed in the representation of the model’s target: SCAPE-normalized predictions were compared with SCAPE-normalized observations. Directional metrics are invariant to rescaling individual observed profiles, whereas the effect-size correlation refers to raw L2 norms for raw models and to SCAPE-normalized norms for SCAPE models.

#### Compared configurations

To show how performance changes with more data, a better perturbation representation and SCAPE, we compared three variants, each trained with raw and with SCAPE targets: (i) K562-GW training perturbations only, with GO descriptors; (ii) K562-GW plus HCT116 and HEK293T, with GO descriptors; and (iii) K562-GW plus HCT116 and HEK293T, with the sum of projected GO descriptors and learnable perturbation embeddings. All variants used the same architecture, loss, effect-size sampling, training schedule and epoch selection. For each variant and target representation, metrics were averaged over the five folds, and raw and SCAPE models were compared fold by fold (Figure 4D, Supplementary Figure 11).

## Acknowledgements

The authors used generative AI from OpenAI and Anthropic to assist with language and grammar of the initial draft manuscript.

## Contributions

GCs and BSz designed the research. ZsGy and GS performed the data analysis. BC, MSz, and GCs performed the modelling and evaluation. All authors contributed to writing the manuscript.

## Competing interests

All authors are full-time employees of Turbine Ltd., KSz is a founder as well.

## Code and data availability

All datasets used in this study are publicly available through their respective original publications. The implementation of SCAPE for correcting Perturb-seq data is publicly available at https://github.com/turbine-ai/SCAPE-public. The code used to reproduce the analyses and computational modelling results presented in this study will be made publicly available on GitHub in a subsequent revision of the manuscript.

