## Supplementary for "Sampling-Calibrated Adjustment of Perturbation Effects harmonizes Perturb-Seq datasets and improves Virtual Cell models"

[*] correspondence: bence.szalai@turbine.ai


#### Supplementary

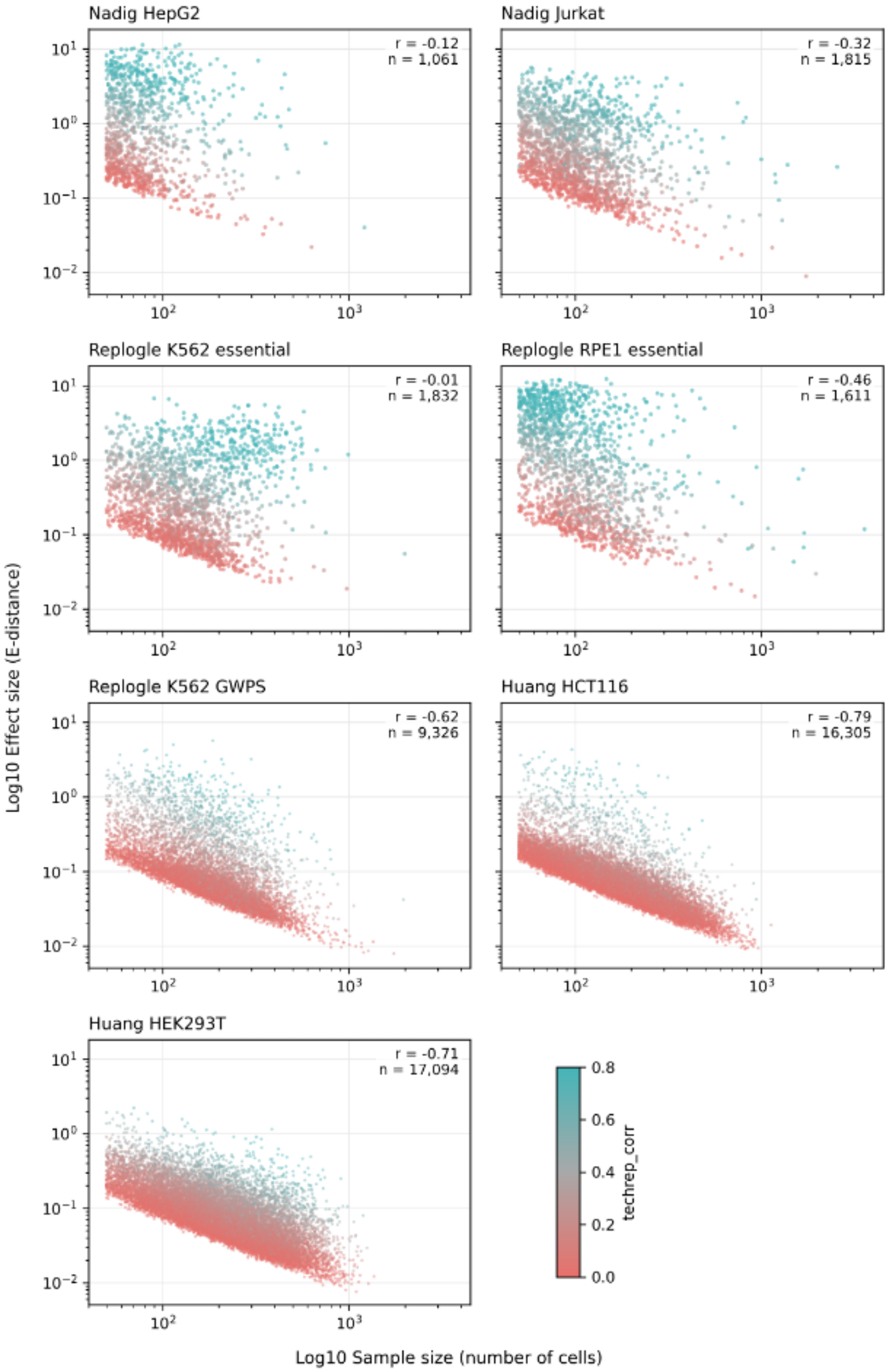



Supplementary Figure 1: Association between cell count and Energy Distance: *Association between log10 cell count (x axis) and perturbation effect size (log10 E-distance to non-targeting control cells, y axis) in the seven CRISPRi Perturb-seq screens (Nadig et al.: HepG2, Jurkat; Replogle et al.: K562 essential, RPE1 essential, K562 genome-wide; Huang et al.: HCT116, HEK293T). Each dot is one perturbation with at least 50 cells. Colour code represents technical reproducibility (techrep_corr). r: Pearson correlation between log10 cell count and log10 E-distance; n: number of perturbations.*

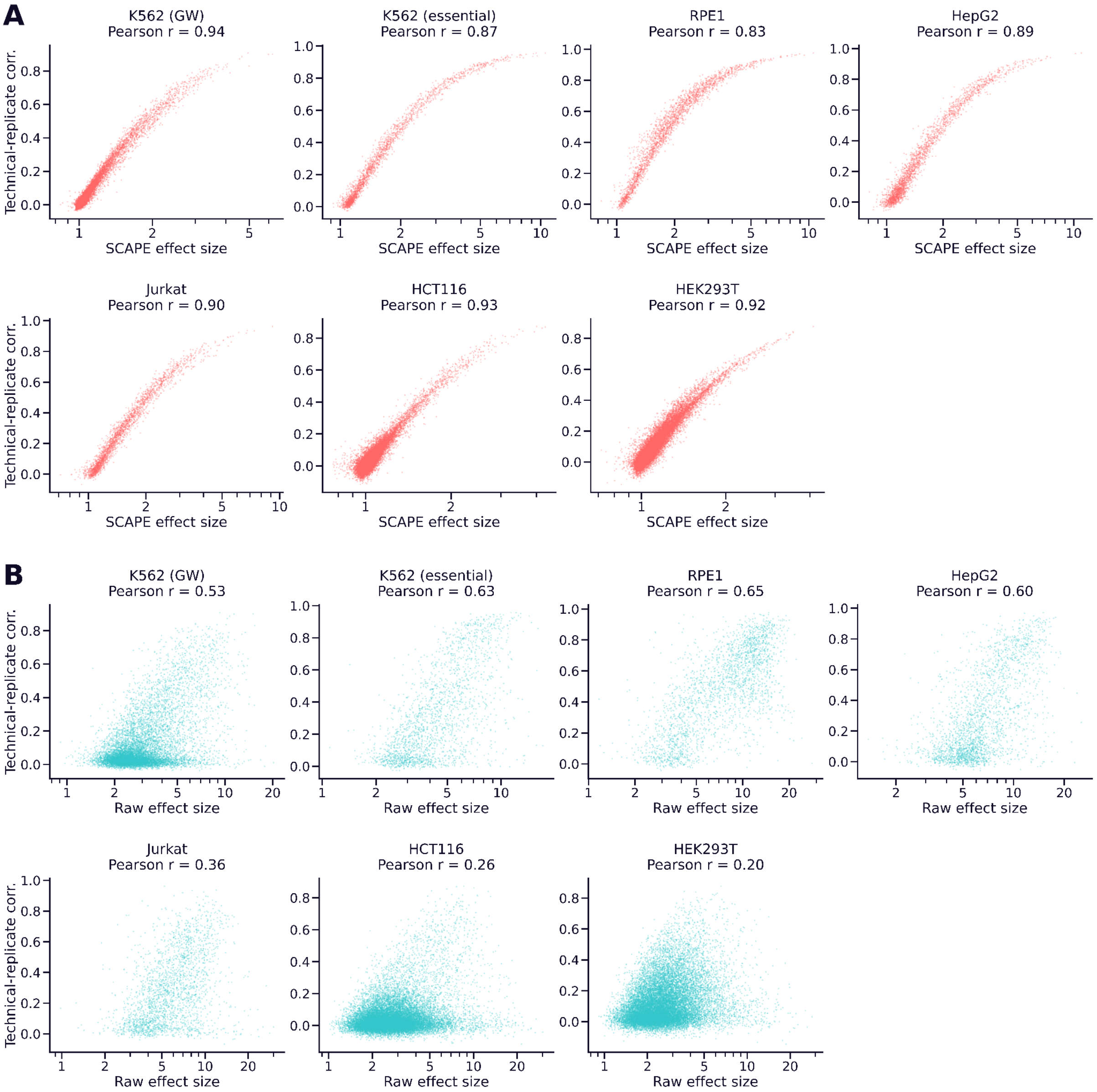


Supplementary Figure 2: Cell-count-corrected effect size tracks perturbation reproducibility across seven Perturb-seq screens. *Each point is one genetic perturbation. X-axis: effect size, y-axis: technical reproducibility. Pearson correlation between effect size and technical-reproducibility in subtitles. (A) SCAPE effect size (B) Raw effect size: the uncorrected DE norm.*

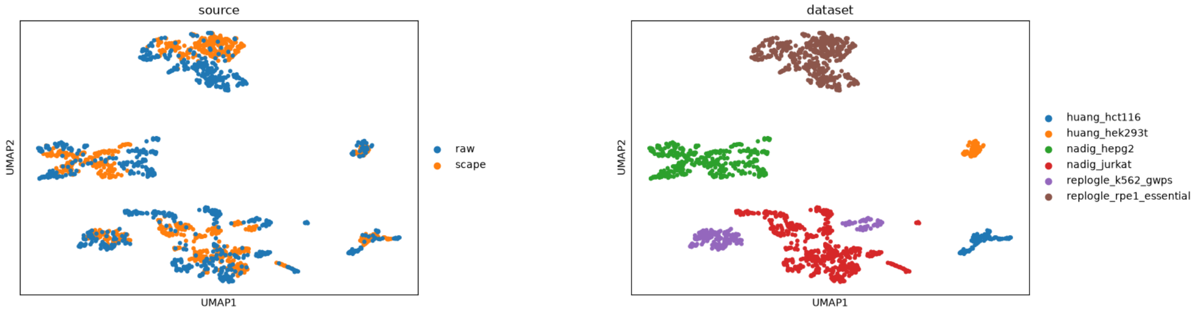


Supplementary Figure 3: Pseudo-bulk profiles before and after SCAPE correction. *UMAP embedding of perturbation pseudo-bulk profiles from six Perturb-seq screens. Left: coloured by profile type (raw, SCAPE). Right: coloured by dataset. Raw and SCAPE profiles occupy the same cell-line-specific regions.*

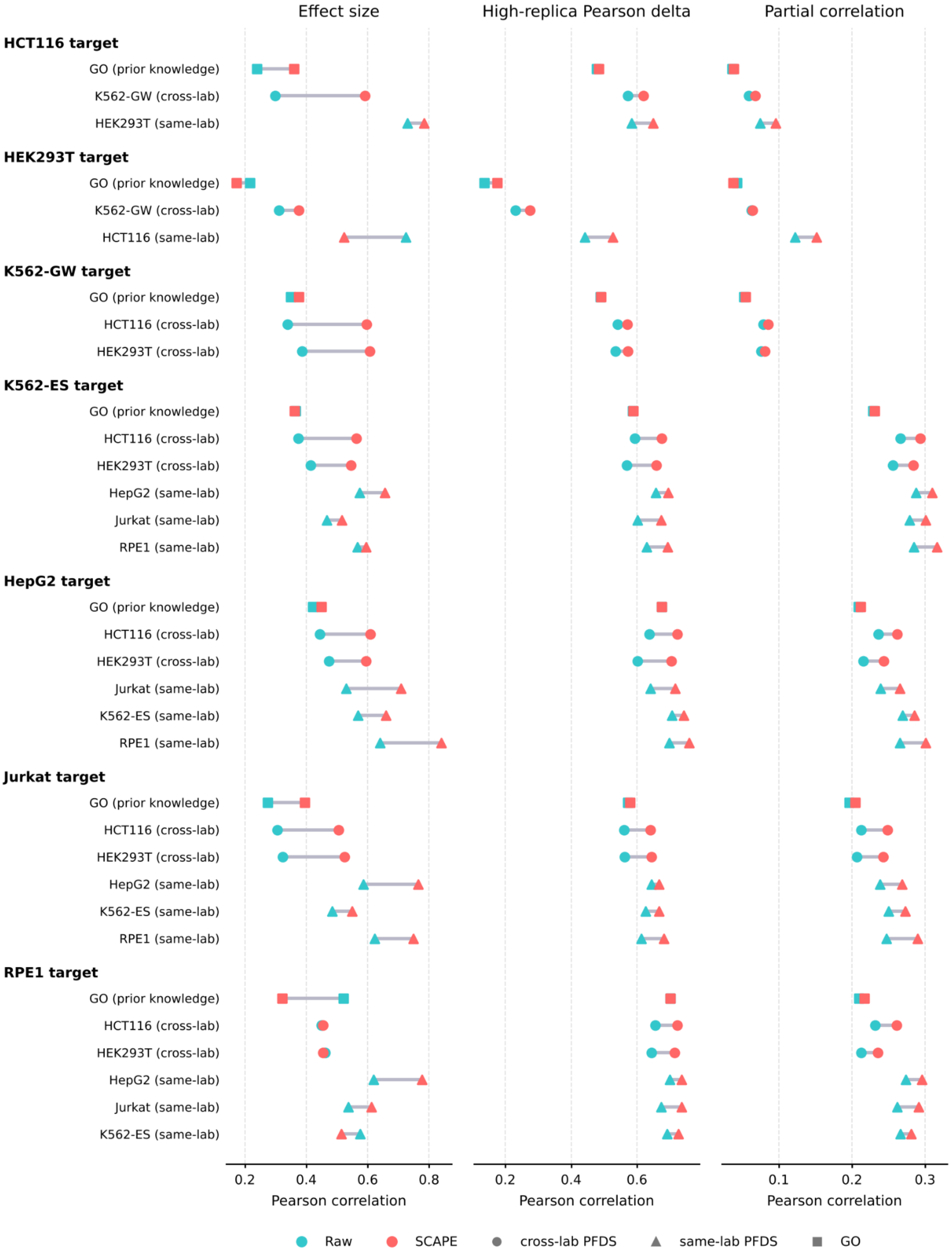


Supplementary Figure 4: Perturbation-exclusive benchmark results for every target and feature source. *Each row is one target–descriptor configuration: GO embedding (squares), cross-lab PFDS source (circles) or same-lab PFDS source (triangles). Markers show the mean over five cross-validation folds for raw (teal) and SCAPE-normalized (coral) targets and descriptors. Left: effect-size correlation across all test perturbations. Middle: Pearson delta . Right: partial correlation after regressing out the mean training response. Fold-level means and standard deviations are listed in Supplementary Table 1.*

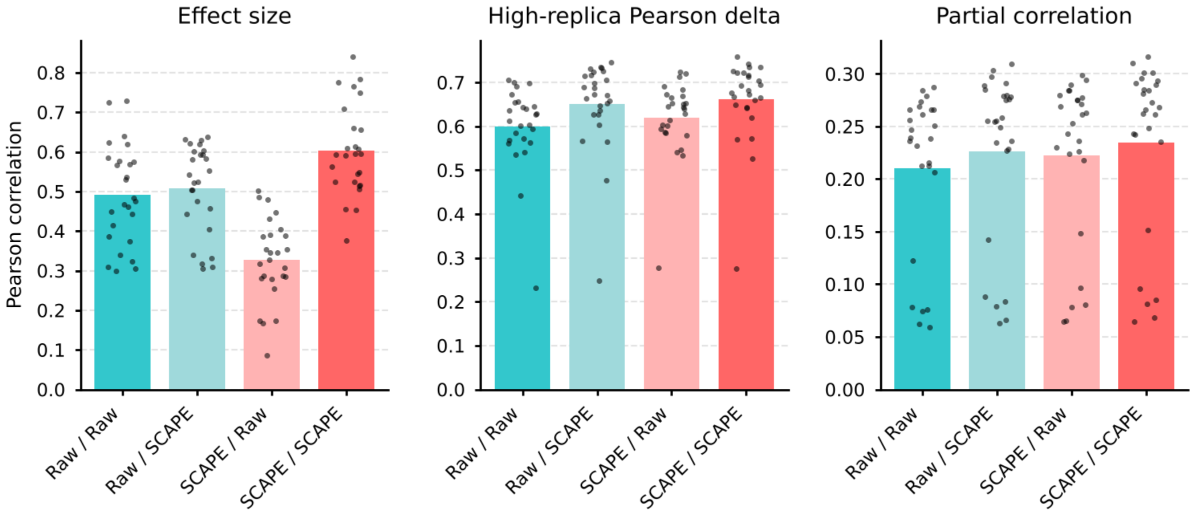


Supplementary Figure 5: Factorial decomposition of the perturbation-exclusive benchmark. *Bars show the mean over the 26 PFDS target–source configurations, and points show the individual configurations, each averaged over five folds. Labels on the x axis give the target and descriptor representation (target / descriptor). Raw / Raw: 0.49, 0.600 and 0.210 (effect-size correlation, high-replica Pearson delta and partial correlation, respectively), Raw / SCAPE: 0.51, 0.651 and 0.226, SCAPE / Raw: 0.33, 0.620 and 0.223, SCAPE / SCAPE: 0.60, 0.661 and 0.234. Per-configuration results of the four combinations are shown in Supplementary Figure 6.*

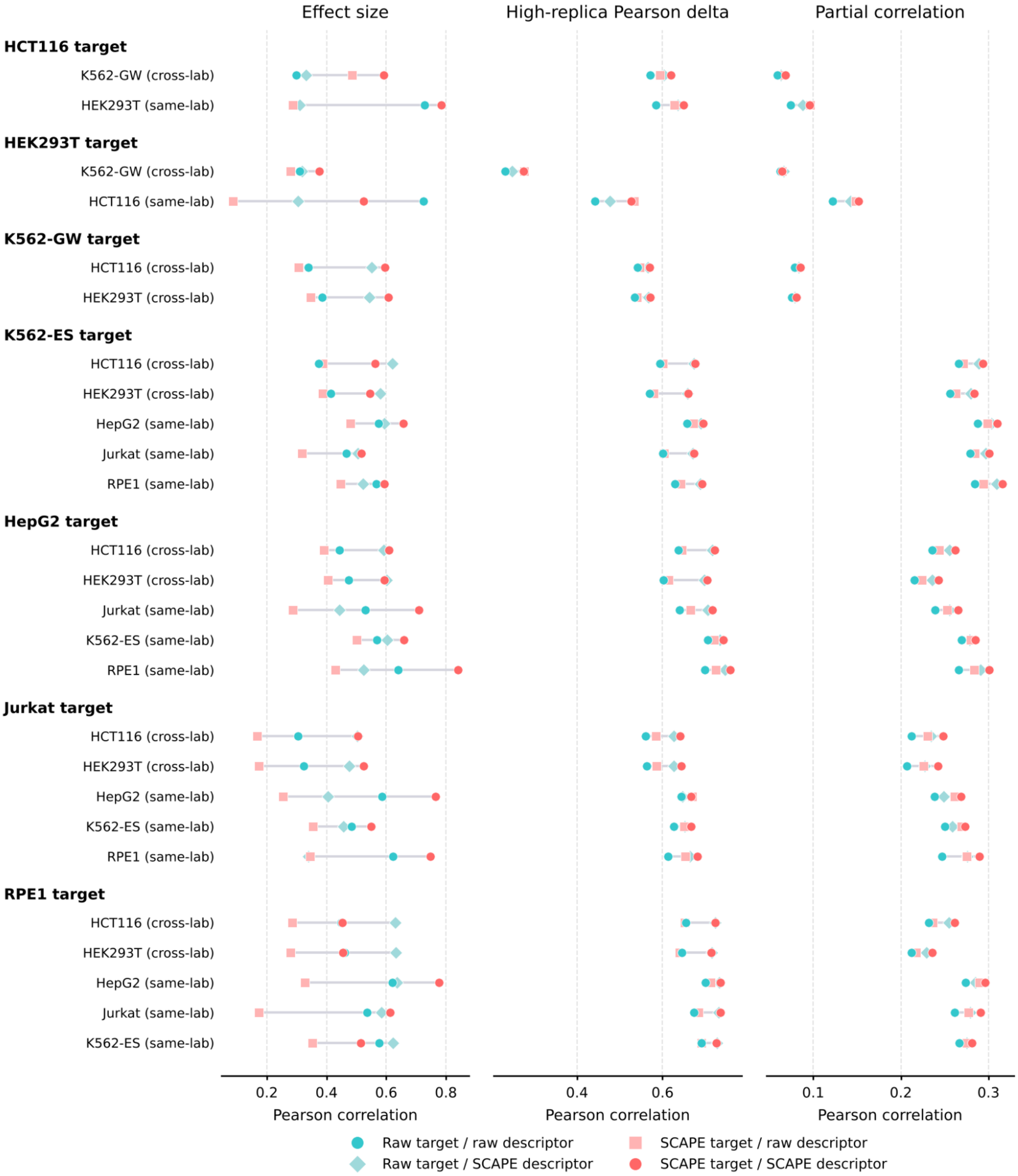


Supplementary Figure 6: All four combinations of raw and SCAPE-normalized targets and descriptors for every PFDS configuration of the perturbation-exclusive benchmark. *Each row is one target–source configuration. Markers show the mean over five cross-validation folds for raw target / raw descriptor (teal circles), raw target / SCAPE descriptor (light teal diamonds), SCAPE target / raw descriptor (light coral squares) and SCAPE target / SCAPE descriptor (coral circles). Left: effect-size correlation. Middle: Pearson delta Right: partial correlation. Within a target representation, models are evaluated against identical observed profiles. Values are listed in Supplementary Table 2.*

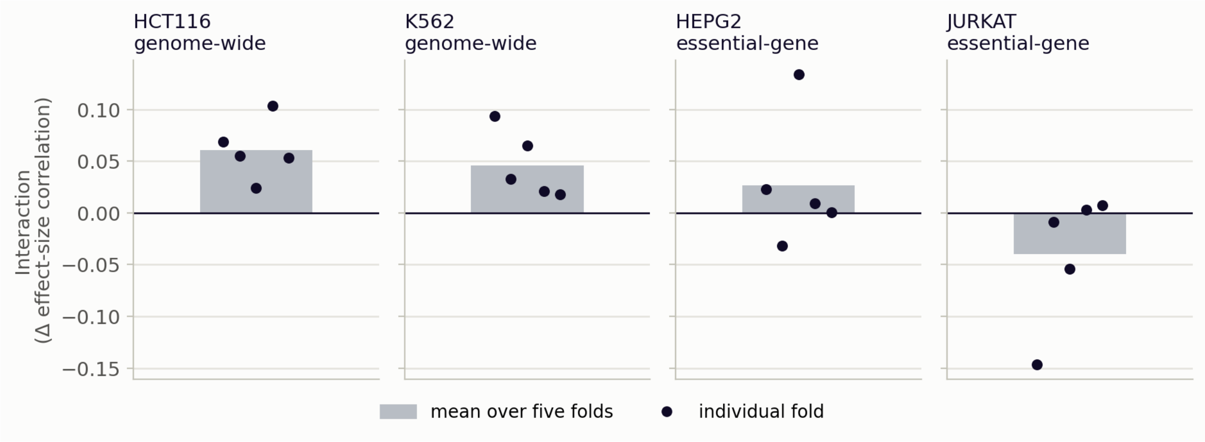



Supplementary Figure 7: *Per-fold interaction (DepMap gain on SCAPE'd minus raw targets, effect-size correlation) for HCT116, K562-GW, HepG2 and Jurkat. Bars: mean over five folds; dots: individual folds*

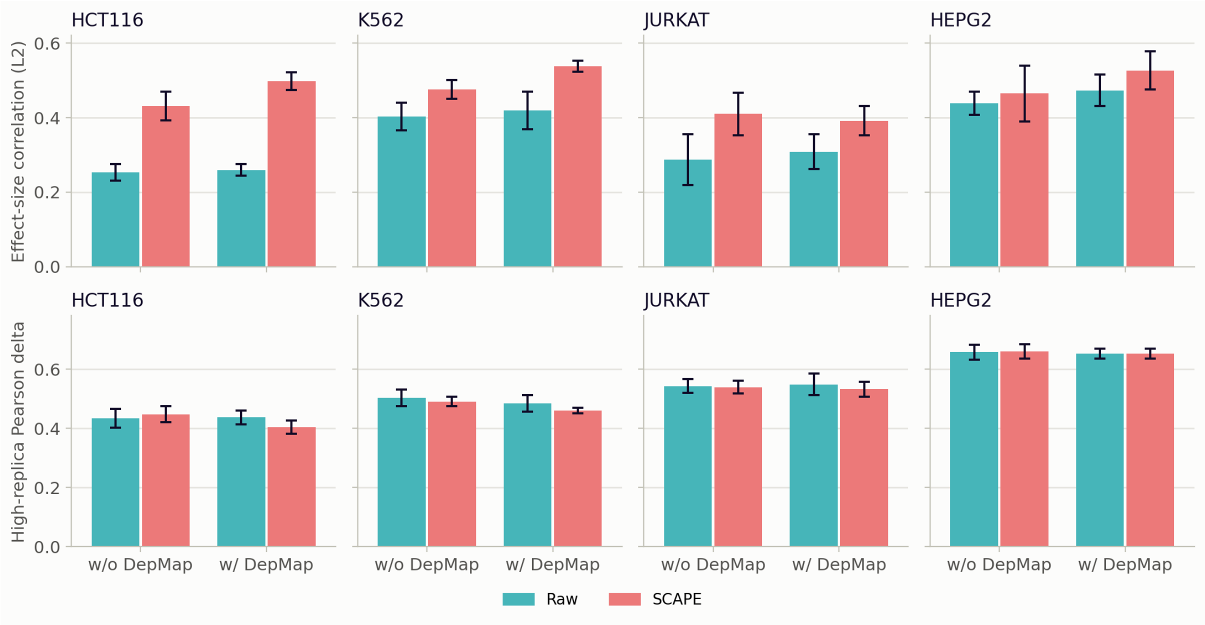



Supplementary Figure 8: *Effect-size correlation (top) and high-replica Pearson delta (bottom) for HCT116, K562, Jurkat and HepG2, on raw (teal) and SCAPE'd (coral) targets, w/o and w/ DepMap, as in Fig. 4C. Bars: mean ± s.d. over five folds.*

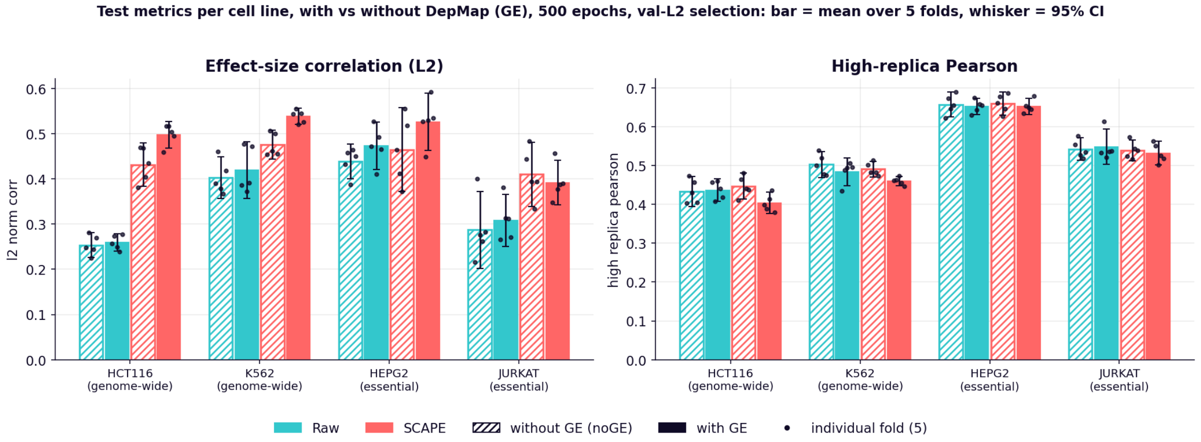


Supplementary Figure 9: *Test metrics per screen with (solid) and without (hatched) DepMap, on raw (teal) and SCAPE'd (coral) targets : effect-size correlation (left) and high-replica Pearson delta (right). Bars: mean over five folds; whiskers: 95% t-interval; dots: individual folds*

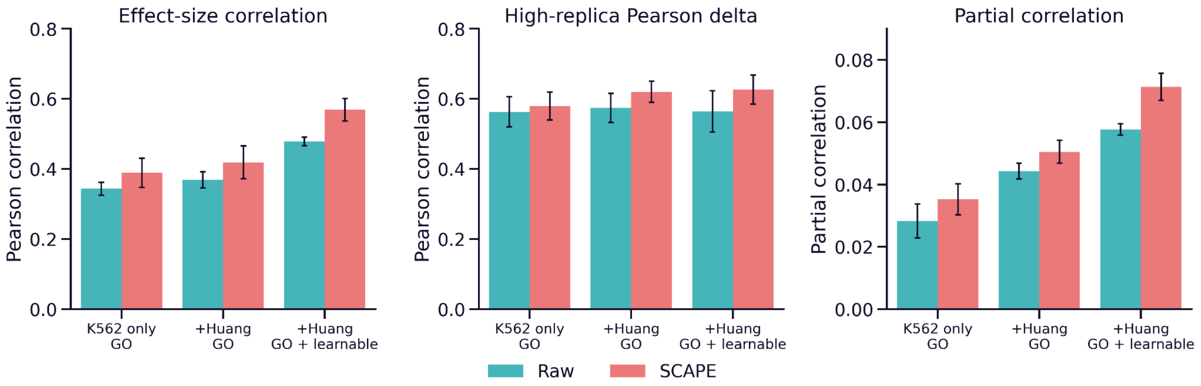


Supplementary Figure 10: Cell context generalization benchmark across model variants. *MLPs were evaluated by 5-fold perturbation-level cross-validation on K562-GW, trained on K562-GW only with GO descriptors (K562 only, GO), on K562-GW plus the HCT116 and HEK293T screens of Huang et al. with GO descriptors (+Huang, GO), or on the same data with GO descriptors combined with learnable perturbation embeddings (+Huang, GO + learnable). Models were trained on raw (teal) or SCAPE-normalized (coral) targets with effect-size sampling. Bars show the mean over five folds and whiskers the standard deviation. Left: effect-size correlation across all test perturbations. Middle: high-replica Pearson delta (technical reproducibility ≥ 0.6). Right: partial correlation after regressing out the mean K562-GW training response. The right-most variant is shown in Figure 4D.*

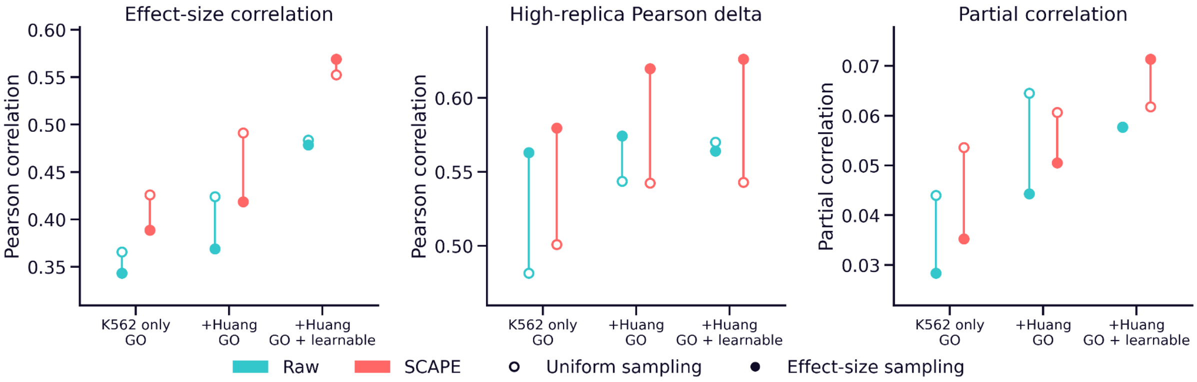


Supplementary Figure 11: Effect-size versus uniform sampling in the cell context generalization benchmark. *The three model variants of Supplementary Figure 10 were trained with uniform sampling (hollow markers) or effect-size sampling (filled markers), on raw (teal) or SCAPE-normalized (coral) targets. Markers show the mean over five folds, and lines join the two sampling strategies of the same variant and target representation. Effect-size sampling increased the high-replica Pearson delta of every SCAPE model by about 0.08. For SCAPE models, it decreased effect-size correlation of the GO-only variants and increased it for the variant with learnable perturbation embeddings, and it decreased partial correlation of the GO-only variants. With uniform sampling, SCAPE improved the high-replica Pearson delta only for the K562-only variant (0.48 to 0.50), not for the variants trained with the Huang et al. screens. Left: effect-size correlation. Middle: high-replica Pearson delta. Right: partial correlation.*

### Tables

Supplementary Table 1: Perturbation-exclusive benchmark results per target and descriptor source. *Values are mean ± standard deviation over five cross-validation folds for raw and SCAPE-normalized targets and descriptors. ES: effect-size correlation, HR: high-replica Pearson delta (technical reproducibility ≥ 0.4), PC: partial correlation. n: number of benchmark perturbations of the target, n repr.: number of technically reproducible perturbations among them. GO descriptors are identical in both conditions, so only the target representation differs.*

| Target | n | n repr. | Source | ES raw | ES SCAPE | HR raw | HR SCAPE | PC raw | PC SCAPE |
|---|---|---|---|---|---|---|---|---|---|
| HCT116 | 9,444 | 425 | GO | 0.24 ± 0.04 | 0.36 ± 0.03 | 0.48 ± 0.03 | 0.48 ± 0.03 | 0.04 ± 0.00 | 0.04 ± 0.00 |
| | | | K562-GW (cross-lab) | 0.30 ± 0.03 | 0.59 ± 0.04 | 0.57 ± 0.03 | 0.62 ± 0.02 | 0.06 ± 0.00 | 0.07 ± 0.00 |
| | | | HEK293T (same-lab) | 0.73 ± 0.01 | 0.78 ± 0.04 | 0.58 ± 0.04 | 0.65 ± 0.03 | 0.07 ± 0.00 | 0.10 ± 0.00 |
| HEK293T | 9,444 | 601 | GO | 0.22 ± 0.03 | 0.17 ± 0.01 | 0.14 ± 0.02 | 0.17 ± 0.02 | 0.04 ± 0.00 | 0.04 ± 0.00 |
| | | | K562-GW (cross-lab) | 0.31 ± 0.06 | 0.38 ± 0.02 | 0.23 ± 0.03 | 0.27 ± 0.02 | 0.06 ± 0.01 | 0.06 ± 0.00 |
| | | | HCT116 (same-lab) | 0.72 ± 0.03 | 0.52 ± 0.02 | 0.44 ± 0.01 | 0.53 ± 0.04 | 0.12 ± 0.00 | 0.15 ± 0.00 |
| K562-GW | 9,444 | 750 | GO | 0.35 ± 0.02 | 0.37 ± 0.03 | 0.49 ± 0.01 | 0.49 ± 0.01 | 0.05 ± 0.00 | 0.05 ± 0.00 |
| | | | HCT116 (cross-lab) | 0.34 ± 0.06 | 0.60 ± 0.03 | 0.54 ± 0.01 | 0.57 ± 0.02 | 0.08 ± 0.00 | 0.09 ± 0.01 |
| | | | HEK293T (cross-lab) | 0.39 ± 0.07 | 0.61 ± 0.04 | 0.53 ± 0.02 | 0.57 ± 0.02 | 0.08 ± 0.00 | 0.08 ± 0.01 |
| K562-ES | 1,944 | 640 | GO | 0.36 ± 0.05 | 0.36 ± 0.06 | 0.59 ± 0.03 | 0.59 ± 0.03 | 0.23 ± 0.02 | 0.23 ± 0.02 |
| | | | HCT116 (cross-lab) | 0.37 ± 0.06 | 0.56 ± 0.06 | 0.59 ± 0.01 | 0.68 ± 0.01 | 0.27 ± 0.01 | 0.29 ± 0.02 |

| | | | | | | | | | |
|---|---|---|---|---|---|---|---|---|---|
| | | | HEK293T (cross-lab) | 0.41 ± 0.05 | 0.55 ± 0.07 | 0.57 ± 0.02 | 0.66 ± 0.01 | 0.26 ± 0.01 | 0.28 ± 0.01 |
| | | | HepG2 (same-lab) | 0.57 ± 0.05 | 0.66 ± 0.05 | 0.66 ± 0.02 | 0.69 ± 0.01 | 0.29 ± 0.01 | 0.31 ± 0.01 |
| | | | Jurkat (same-lab) | 0.47 ± 0.03 | 0.52 ± 0.05 | 0.60 ± 0.02 | 0.67 ± 0.01 | 0.28 ± 0.02 | 0.30 ± 0.02 |
| | | | RPE1 (same-lab) | 0.57 ± 0.03 | 0.59 ± 0.02 | 0.63 ± 0.03 | 0.69 ± 0.01 | 0.28 ± 0.01 | 0.32 ± 0.01 |
| HepG2 | 1,944 | 648 | GO | 0.42 ± 0.06 | 0.45 ± 0.07 | 0.67 ± 0.01 | 0.68 ± 0.01 | 0.21 ± 0.02 | 0.21 ± 0.02 |
| | | | HCT116 (cross-lab) | 0.44 ± 0.08 | 0.61 ± 0.02 | 0.64 ± 0.02 | 0.72 ± 0.02 | 0.24 ± 0.02 | 0.26 ± 0.02 |
| | | | HEK293T (cross-lab) | 0.47 ± 0.06 | 0.59 ± 0.02 | 0.60 ± 0.01 | 0.70 ± 0.02 | 0.22 ± 0.01 | 0.24 ± 0.02 |
| | | | Jurkat (same-lab) | 0.53 ± 0.07 | 0.71 ± 0.04 | 0.64 ± 0.02 | 0.72 ± 0.01 | 0.24 ± 0.01 | 0.27 ± 0.02 |
| | | | K562-ES (same-lab) | 0.57 ± 0.03 | 0.66 ± 0.04 | 0.71 ± 0.01 | 0.74 ± 0.01 | 0.27 ± 0.02 | 0.28 ± 0.02 |
| | | | RPE1 (same-lab) | 0.64 ± 0.03 | 0.84 ± 0.02 | 0.70 ± 0.01 | 0.76 ± 0.01 | 0.27 ± 0.02 | 0.30 ± 0.02 |
| Jurkat | 1,944 | 557 | GO | 0.27 ± 0.05 | 0.39 ± 0.05 | 0.57 ± 0.02 | 0.58 ± 0.02 | 0.20 ± 0.01 | 0.20 ± 0.01 |
| | | | HCT116 (cross-lab) | 0.31 ± 0.07 | 0.51 ± 0.05 | 0.56 ± 0.02 | 0.64 ± 0.01 | 0.21 ± 0.01 | 0.25 ± 0.01 |
| | | | HEK293T (cross-lab) | 0.32 ± 0.04 | 0.52 ± 0.04 | 0.56 ± 0.03 | 0.64 ± 0.01 | 0.21 ± 0.01 | 0.24 ± 0.01 |
| | | | HepG2 (same-lab) | 0.59 ± 0.04 | 0.76 ± 0.03 | 0.64 ± 0.02 | 0.67 ± 0.01 | 0.24 ± 0.01 | 0.27 ± 0.01 |
| | | | K562-ES (same-lab) | 0.48 ± 0.06 | 0.55 ± 0.07 | 0.63 ± 0.02 | 0.67 ± 0.01 | 0.25 ± 0.01 | 0.27 ± 0.01 |
| | | | RPE1 (same-lab) | 0.62 ± 0.03 | 0.75 ± 0.03 | 0.61 ± 0.01 | 0.68 ± 0.01 | 0.25 ± 0.01 | 0.29 ± 0.01 |
| RPE1 | 1,944 | 1,215 | GO | 0.52 ± 0.03 | 0.32 ± 0.04 | 0.70 ± 0.01 | 0.70 ± 0.01 | 0.21 ± 0.01 | 0.22 ± 0.01 |
| | | | HCT116 (cross-lab) | 0.45 ± 0.11 | 0.45 ± 0.08 | 0.65 ± 0.02 | 0.72 ± 0.01 | 0.23 ± 0.01 | 0.26 ± 0.01 |
| | | | HEK293T (cross-lab) | 0.46 ± 0.09 | 0.45 ± 0.05 | 0.64 ± 0.02 | 0.71 ± 0.01 | 0.21 ± 0.01 | 0.24 ± 0.01 |
| | | | HepG2 (same-lab) | 0.62 ± 0.04 | 0.78 ± 0.04 | 0.70 ± 0.02 | 0.74 ± 0.01 | 0.27 ± 0.01 | 0.30 ± 0.01 |
| | | | Jurkat (same-lab) | 0.54 ± 0.05 | 0.61 ± 0.07 | 0.67 ± 0.01 | 0.74 ± 0.01 | 0.26 ± 0.01 | 0.29 ± 0.01 |
| | | | K562-ES (same-lab) | 0.58 ± 0.03 | 0.51 ± 0.08 | 0.69 ± 0.01 | 0.73 ± 0.01 | 0.27 ± 0.01 | 0.28 ± 0.01 |

Supplementary Table 2: Factorial results of the perturbation-exclusive benchmark. *Mean over five cross-validation folds for each PFDS configuration and each combination of target and descriptor representation (target / descriptor, with R for raw and S for SCAPE). ES: effect-size correlation, HR: high-replica Pearson delta (technical reproducibility ≥ 0.4).*

| Target | Source | Relation | ES R/R | ES R/S | ES S/R | ES S/S | HR R/R | HR R/S | HR S/R | HR S/S |
|---|---|---|---|---|---|---|---|---|---|---|
| HCT116 | K562-GW | cross-lab | 0.30 | 0.33 | 0.48 | 0.59 | 0.57 | 0.60 | 0.59 | 0.62 |
| | HEK293T | same-lab | 0.73 | 0.31 | 0.29 | 0.78 | 0.58 | 0.64 | 0.63 | 0.65 |
| HEK293T | K562-GW | cross-lab | 0.31 | 0.32 | 0.28 | 0.38 | 0.23 | 0.25 | 0.28 | 0.27 |
| | HCT116 | same-lab | 0.72 | 0.30 | 0.09 | 0.52 | 0.44 | 0.48 | 0.53 | 0.53 |
| K562-GW | HCT116 | cross-lab | 0.34 | 0.55 | 0.31 | 0.60 | 0.54 | 0.57 | 0.55 | 0.57 |
| | HEK293T | cross-lab | 0.39 | 0.54 | 0.35 | 0.61 | 0.53 | 0.57 | 0.54 | 0.57 |
| K562-ES | HCT116 | cross-lab | 0.37 | 0.62 | 0.39 | 0.56 | 0.59 | 0.67 | 0.60 | 0.68 |
| | HEK293T | cross-lab | 0.41 | 0.58 | 0.39 | 0.55 | 0.57 | 0.66 | 0.58 | 0.66 |
| | HepG2 | same-lab | 0.57 | 0.59 | 0.48 | 0.66 | 0.66 | 0.69 | 0.67 | 0.69 |
| | Jurkat | same-lab | 0.47 | 0.50 | 0.32 | 0.52 | 0.60 | 0.67 | 0.60 | 0.67 |
| | RPE1 | same-lab | 0.57 | 0.52 | 0.45 | 0.59 | 0.63 | 0.69 | 0.64 | 0.69 |
| HepG2 | HCT116 | cross-lab | 0.44 | 0.59 | 0.39 | 0.61 | 0.64 | 0.72 | 0.65 | 0.72 |
| | HEK293T | cross-lab | 0.47 | 0.60 | 0.40 | 0.59 | 0.60 | 0.70 | 0.61 | 0.70 |
| | Jurkat | same-lab | 0.53 | 0.44 | 0.29 | 0.71 | 0.64 | 0.71 | 0.66 | 0.72 |
| | K562-ES | same-lab | 0.57 | 0.60 | 0.50 | 0.66 | 0.71 | 0.73 | 0.72 | 0.74 |
| | RPE1 | same-lab | 0.64 | 0.52 | 0.43 | 0.84 | 0.70 | 0.75 | 0.72 | 0.76 |
| Jurkat | HCT116 | cross-lab | 0.31 | 0.50 | 0.17 | 0.51 | 0.56 | 0.63 | 0.58 | 0.64 |
| | HEK293T | cross-lab | 0.32 | 0.48 | 0.17 | 0.52 | 0.56 | 0.63 | 0.59 | 0.64 |
| | HepG2 | same-lab | 0.59 | 0.41 | 0.25 | 0.76 | 0.64 | 0.65 | 0.67 | 0.67 |
| | K562-ES | same-lab | 0.48 | 0.46 | 0.35 | 0.55 | 0.63 | 0.65 | 0.65 | 0.67 |
| | RPE1 | same-lab | 0.62 | 0.34 | 0.35 | 0.75 | 0.61 | 0.66 | 0.65 | 0.68 |
| RPE1 | HCT116 | cross-lab | 0.45 | 0.63 | 0.29 | 0.45 | 0.65 | 0.72 | 0.65 | 0.72 |
| | HEK293T | cross-lab | 0.46 | 0.63 | 0.28 | 0.45 | 0.64 | 0.72 | 0.64 | 0.71 |
| | HepG2 | same-lab | 0.62 | 0.64 | 0.33 | 0.78 | 0.70 | 0.73 | 0.71 | 0.74 |
| | Jurkat | same-lab | 0.54 | 0.58 | 0.17 | 0.61 | 0.67 | 0.73 | 0.68 | 0.74 |
| | K562-ES | same-lab | 0.58 | 0.62 | 0.35 | 0.51 | 0.69 | 0.73 | 0.69 | 0.73 |

### Supplementary Notes

#### Supplementary Note 1. Finite-cell sampling inflates pseudo-bulk effect magnitudes

Let $c_i \in \mathbb{N}_0^G$ denote the UMI count vector of cell $i$ over the $G$ genes of the panel and $s_i$ its total UMI count. The expression vector $x_i \in \mathbb{R}^G$ of cell $i$ is obtained by count normalization to $L$ counts per cell ($L = 10^4$ in this study) followed by the log1p transformation,

$$x_{ig} = \log\left(1 + L\,\frac{c_{ig}}{s_i}\right), \quad g = 1, \ldots, G. \tag{1}$$

Because $x_i$ depends only on the counts of cell $i$, this transformation preserves independence between cells. The pseudo-bulk representation of a condition containing $n$ cells is

$$m_n = \frac{1}{n}\sum_{i=1}^{n} x_i. \tag{2}$$

The estimated pseudo-bulk differential-expression (PB-DE) vector between a perturbed condition $p$ and its control is

$$d_p = m_p - m_{\mathrm{ctrl}}, \tag{3}$$

where $m_p$ and $m_{\mathrm{ctrl}}$ are the means over the $n_p$ perturbed and the $n_{\mathrm{ctrl}}$ control cells, respectively. If the corresponding population means are $\mu_p$ and $\mu_{\mathrm{ctrl}}$, the true perturbation effect (a difference of mean log1p-expression) is

$$\delta_p = \mu_p - \mu_{\mathrm{ctrl}}. \tag{4}$$

We assume that (A1) the perturbed cells are independent and identically distributed (i.i.d.) draws from a population with covariance matrix $\Sigma_p$, (A2) the control cells are i.i.d. draws from a population with covariance matrix $\Sigma_{\mathrm{ctrl}}$, and (A3) the perturbed and the control samples are independent of each other. Then

$$\mathbb{E}[d_p] = \delta_p, \qquad \mathrm{Cov}(d_p) = \frac{\Sigma_p}{n_p} + \frac{\Sigma_{\mathrm{ctrl}}}{n_{\mathrm{ctrl}}}. \tag{5}$$

Thus, the PB-DE vector is an unbiased estimate of the population-level effect. Its magnitude, however, is not. For each gene $g$, $\mathbb{E}[d_{pg}^2] = \left(\mathbb{E}[d_{pg}]\right)^2 + \mathrm{Var}(d_{pg}) = \delta_{pg}^2 + \mathrm{Var}(d_{pg})$. Summing over genes, and noting that the per-gene variances $\mathrm{Var}(d_{pg})$ form the diagonal of $\mathrm{Cov}(d_p)$,

$$\mathbb{E}\left[\|d_p\|_2^2\right] = \sum_{g=1}^{G} \mathbb{E}\left[d_{pg}^2\right] = \sum_{g=1}^{G}\left(\delta_{pg}^2 + \mathrm{Var}(d_{pg})\right) = \|\delta_p\|_2^2 + \mathrm{trCov}(d_p),$$

and substituting Eq. (5),

$$\mathbb{E}\left[\left\|d_p\right\|_2^2\right] = \left\|\delta_p\right\|_2^2 + \frac{\mathrm{tr}(\Sigma_p)}{n_p} + \frac{\mathrm{tr}(\Sigma_{\mathrm{ctrl}})}{n_{\mathrm{ctrl}}}. \tag{6}$$

The observed squared magnitude therefore contains the true biological effect plus a strictly positive sampling-variance term. For null perturbations ($\delta_p = 0$), the sampling term is the only contribution, and for weak perturbations it dominates the observed magnitude whenever $\|\delta_p\|_2^2 \ll \mathrm{tr}(\Sigma_p)/n_p$. In typical Perturb-seq designs, there are many more control cells than cells per perturbation ($n_{\mathrm{ctrl}} \gg n_p$), so the control term in Eq. (6) is negligible and the sampling-variance term is set by the number of perturbed cells:

$$\mathbb{E}\left[\left\|d_p\right\|_2^2\right] \approx \left\|\delta_p\right\|_2^2 + \frac{\mathrm{tr}(\Sigma_p)}{n_p}. \tag{7}$$

Taking the square root requires some care, because the square root cannot be moved inside the expectation: by Jensen's inequality, $\mathbb{E}\|d_p\|_2 \leq \sqrt{\mathbb{E}\|d_p\|_2^2}$. However, $\|d_p\|_2^2$ is a sum over thousands of genes, and when the sampling noise is spread over many directions of expression space, its relative fluctuations are small and the norm concentrates around its root-mean-square value (A4). The typical observed magnitude then follows

$$\log_{10}\left\|d_p\right\|_2 \approx \frac{1}{2}\log_{10}\left(\left\|\delta_p\right\|_2^2 + \frac{\mathrm{tr}(\Sigma_p)}{n_p}\right). \tag{8}$$

Viewed as a function of $\log_{10} n_p$ (the axes of Fig. 2D), this curve has two regimes, separated by the cell count $n_p^* = \mathrm{tr}(\Sigma_p)/\|\delta_p\|_2^2$ at which the true effect and the sampling term contribute equally. When the sampling term dominates ($n_p \ll n_p^*$: weak perturbations or few cells), the observed magnitude falls with slope $-1/2$ in log–log space, regardless of the biology. When the true effect dominates ($n_p \gg n_p^*$: strong perturbations or many cells), the curve flattens toward $\log_{10}\|\delta_p\|_2$. Strong perturbations therefore lie above the noise line $\frac{1}{2}\log_{10}(\mathrm{tr}(\Sigma_p)/n_p)$ traced by weak ones.

For control-cell downsampling, the true effect is zero. Let $d(n)$ denote the difference between the mean of a random subsample of $n$ control cells and the control reference $m_{\mathrm{ctrl}}$ computed from $n_{\mathrm{ctrl}}$ other control cells. The subsample and the reference share no cells, so (A1–A3) hold with $\delta_p = 0$ and $\Sigma_p = \Sigma_{\mathrm{ctrl}}$, and Eq. (6) gives $\mathbb{E}\|d(n)\|_2^2 = \mathrm{tr}(\Sigma_{\mathrm{ctrl}})(1/n + 1/n_{\mathrm{ctrl}})$. If the control reference is estimated from substantially more cells than the downsampled profile ($n \ll n_{\mathrm{ctrl}}$), the root-mean-square magnitude therefore satisfies

$$\sqrt{\mathbb{E}[\|d(n)\|_2^2]} = \sqrt{\mathrm{tr}(\Sigma_{\mathrm{ctrl}})\left(\frac{1}{n} + \frac{1}{n_{\mathrm{ctrl}}}\right)} \approx \sqrt{\mathrm{tr}(\Sigma_{\mathrm{ctrl}})}\, n^{-1/2}. \tag{9}$$

As above, $\|d(n)\|_2$ concentrates around this value, up to a factor $c \leq 1$ (the Jensen gap) that is close to one. This factor is approximately independent of $n$, because $\sqrt{n}\,d(n)$ has covariance $\Sigma_{\mathrm{ctrl}}$ for every $n$ and its distribution quickly approaches a fixed Gaussian (central limit theorem). It therefore shifts the intercept but not the slope, and the typical observed L2 magnitude approximately follows

$$\log_{10}\|d(n)\|_2 \approx C - \frac{1}{2}\log_{10} n, \qquad C = \frac{1}{2}\log_{10}\mathrm{tr}(\Sigma_{\mathrm{ctrl}}) + \log_{10} c, \tag{10}$$

predicting a slope of −0.5 in log–log space.

**Assumptions.** The derivation relies on independent sampling of cells within and between conditions (A1–A3); batch or lane effects that are not shared between perturbed and control cells would add a variance component that does not shrink with $n_p$. Concentration of the norm (A4) holds when the expression covariance is not dominated by a few directions, and can be checked from the control covariance. Applying a single null curve estimated from control cells to all perturbations, as SCAPE does, further assumes $\mathrm{tr}(\Sigma_p) \approx \mathrm{tr}(\Sigma_{\mathrm{ctrl}})$, i.e. that perturbations do not substantially change the total cell-to-cell variance; perturbation-specific variances could be estimated where enough cells are available.
